# Benchmarking sequence-to-function models across regulatory genomics tasks and biological contexts

**DOI:** 10.64898/2026.12.02.770709

**Authors:** Xiwen Cao, Zhifan Xiang, Leiming Cao, Yang Yang, Jiapei Yuan

**Affiliations:** State Key Laboratory of Experimental Hematology, National Clinical Research Center for Blood Diseases, Haihe Laboratory of Cell Ecosystem, Institute of Hematology and Blood Diseases Hospital, Chinese Academy of Medical Sciences and Peking Union Medical College, Tianjin, 300020, China; Tianjin Institutes of Health Science, Tianjin, 301600, China; The Province and Ministry Co-sponsored Collaborative Innovation Center for Medical Epigenetics, State Key Laboratory of Experimental Hematology, Tianjin Key Laboratory of Inflammatory Biology, Department of Bioinformatics, School of Basic Medical Sciences, Tianjin Medical University, Tianjin 300070, China; Department of Pharmacology, School of Basic Medical Sciences, Tianjin Medical University, Tianjin, China

**Author notes:** **Correspondence:** Yang Yang and Jiapei Yuan.

## Abstract

Sequence-to-function models predict regulatory activity directly from DNA sequence, yet their performance across tasks and biological contexts remains poorly characterized. Here, we benchmarked six models—ChromBPNet, ASAP, Enigma, Borzoi, Enformer and AlphaGenome—across chromatin accessibility, histone modification prediction, transcription factor (TF) motif recognition, regulatory grammar and variant effect prediction, including zero-shot evaluation in acute myeloid leukemia (AML) patient samples. Models showed distinct task-dependent strengths: larger-context models better captured distal accessibility and histone signals, whereas higher-resolution models better resolved key motif bases and TF footprints. Models also differed in capturing composite motif-spacing preferences and predicting variant effects. Notably, models with comparable variant prediction performance in cell lines diverged in AML patient samples, with AlphaGenome excelling in effect detection and Enigma in effect direction and size. Shared prediction failures were associated with low motif density and weak experimental signals. Our benchmark delineates the complementary capabilities and limitations of current models and provides practical guidance for model selection across regulatory genomics applications.

## Introduction

Sequence-to-function models predict regulatory activities directly from DNA sequences, including chromatin accessibility, histone modifications, and transcription factor (TF) binding^1^. These models have evolved from early binary classifiers, such as DeepSEA and Basset, to base-resolution models that predict experimental signal profiles, such as BPNet and ChromBPNet, and more recently, multitask models that use megabase-scale sequence contexts to predict thousands of genomic features, including Enformer, Borzoi and AlphaGenome^2–8^. Their increasing availability has created new opportunities to study gene regulation genome-wide in both biological and clinical domains^9, 10^. However, differences in model architecture, input sequence length, prediction resolution and training datasets make it difficult to compare their performance and identify the most suitable model for a given application.

Existing benchmarks of deep learning models for regulatory sequence prediction mainly focused on three aspects. One group of studies benchmarked DNA language models such as DNABERT-2, HyenaDNA, Caduceus and Nucleotide Transformer, evaluating their performance relative to one another and to supervised sequence-to-function models^11–13^. A second group has examined how computational design choices, including model architecture, training strategies and data processing, affect prediction accuracy and interpretability^14, 15^. A third group has investigated model performance in specific biological contexts, including the prediction of cell-type-specific accessible regions and inter-individual gene expression differences using personal genome sequences^16–18^. However, a systematic comparison of current sequence-to-function models across distinct regulatory prediction tasks and biological contexts remains lacking. Consequently, it remains unclear which models are best suited to specific biological questions and application scenarios.

This gap is particularly relevant to experimental and clinical researchers, who often need to select models for specific regulatory prediction tasks rather than genome-wide analyses. Predicting chromatin accessibility, TF motifs and regulatory grammar requires different model capabilities, and performance in established cell lines may not translate to primary tissues or patient samples. A systematic comparison across prediction tasks and biological contexts is therefore needed to establish the strengths and limitations of existing models. Such an evaluation should apply consistent criteria to publicly available models in their original configurations, without task-specific retraining except where pretrained weights were unavailable, to reflect their performance in practical applications.

Here, we benchmarked six recently developed sequence-to-function models: ChromBPNet, ASAP, Enigma, Borzoi, Enformer and AlphaGenome^5–8, 19, 20^. These models span diverse architectures, input sequence contexts, output resolutions and training target coverage. We additionally evaluated two multimodal models, EPCOT and SUCCEED, for histone modification prediction^21, 22^. We assessed model performance across chromatin accessibility, histone modifications, TF motif identification, regulatory grammar and variant effect prediction. We further evaluated their transferability to AML patient samples without additional training and identified genomic regions with shared prediction failures. Model performance varied substantially across tasks, with no single model consistently outperforming the others. Together, these results provide a basis for selecting sequence-to-function models according to specific regulatory prediction tasks and biological contexts.

## Results

### Benchmarking model performance in identifying chromatin-accessible regions

To systematically evaluate sequence-to-function models, we selected six representative models with distinct output resolutions and input sequence contexts: ChromBPNet, ASAP, Enigma, AlphaGenome, Borzoi and Enformer. Their output resolutions range from single-base to 128 bp, while their input sequence lengths span approximately 2 kb to 1 Mb **(Fig. 1a, Supplementary Table S1)**. K562 cells served as the primary evaluation system for chromatin accessibility, TF motif identification, regulatory grammar and variant effect prediction, whereas GM12878 cells were used for histone modification prediction and cross-cell-line validation.

**Figure 1.**
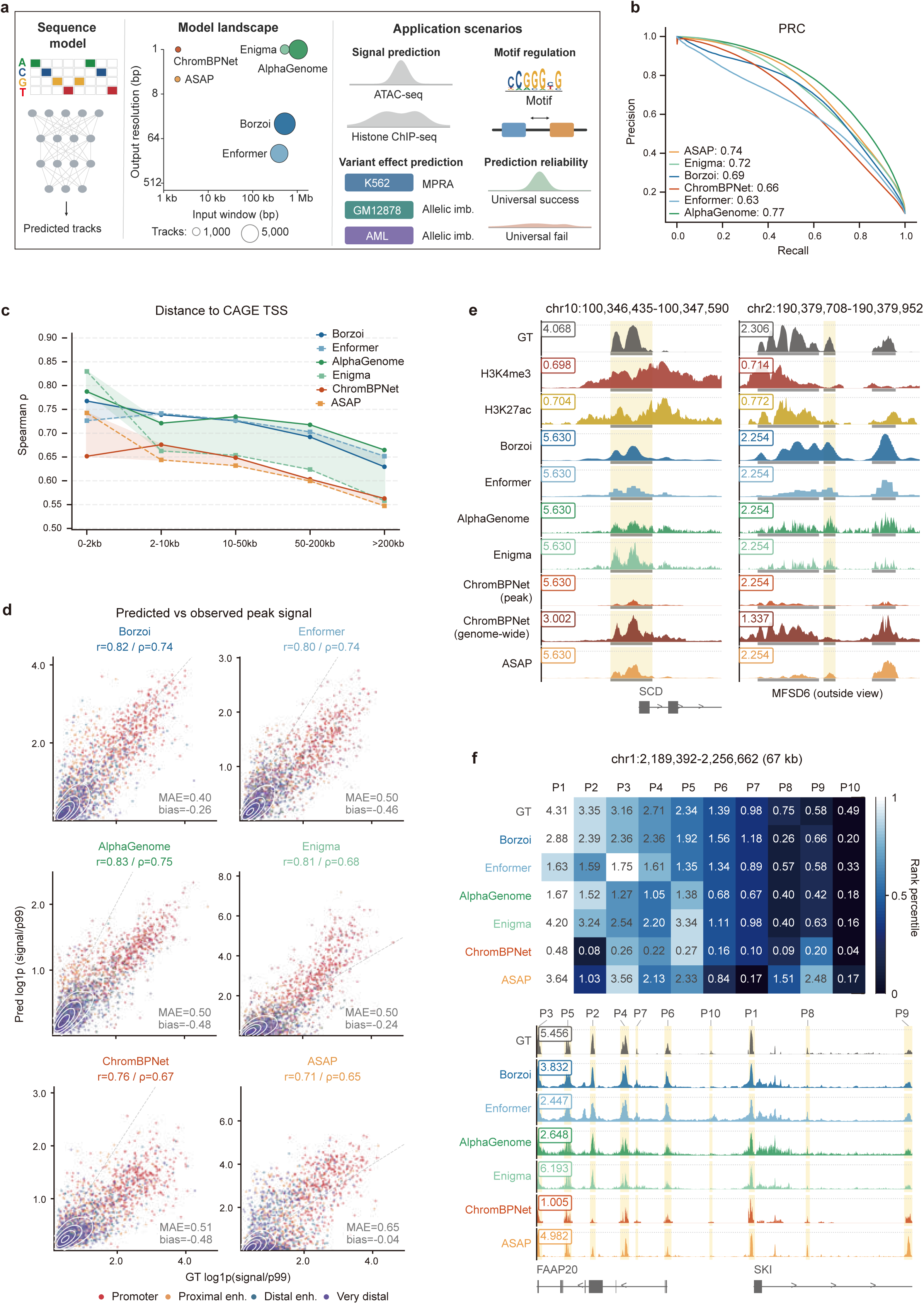
Study design and benchmarking of chromatin accessibility prediction. (**a**) Overview of the benchmark. Left, schematic of model architectures and prediction tasks. Middle, output resolution versus input receptive field for each model. Right, evaluation framework, including tasks, cell lines (K562 and GM12878) and the AML patient cohort. (**b**) Precision–recall curves for genome-wide classification of accessible regions. (**c**) Spearman ρ between predicted and experimental ATAC-seq signals across peaks, stratified by distance to the nearest CAGE-defined TSS (0–2 kb, n = 8,366; 2–10 kb, n = 6,564; 10–50 kb, n = 25,837; 50–200 kb, n = 33,503; >200 kb, n = 23,553). (**d**) Normalized predicted versus experimental signals across individual peaks, shown for each model. Points represent 500 randomly sampled peaks per distance class. Grey shading indicates the density of all peaks, with white contours showing kernel density estimates. The dashed line indicates y = x. Pearson r, Spearman ρ, mean absolute error (MAE) and mean bias (predicted − experimental) were calculated across all peaks. (**e**) Genome browser tracks showing experimental ATAC-seq signals and predictions from six models at a strong promoter peak (*SCD*, chr10:100,346,435–100,347,590; left) and a weak distal enhancer near *MFSD6* (chr2:190,379,708–190,379,952; right). (**f**) Ranking of ten ATAC-seq peaks within a 67-kb region (chr1:2,189,000–2,257,000). Top, heatmap of within-region peak ranks scaled to [0, 1] based on experimental signals (reference, top row) and model predictions; cells show normalized signal values. Bottom, predicted signal tracks, with Spearman ρ and Pearson r calculated within the region (local) and across all peaks (genome-wide).

#### Identification of accessible regions

Identifying accessible chromatin regions is a fundamental application of sequence-to-function models, particularly when experimental data are unavailable. Because ATAC-seq peaks cover only a small proportion of the genome, we used the area under the precision–recall curve (auPRC), rather than auROC, to evaluate genome-wide peak discrimination (**Fig. 1b; Supplementary Fig. S1a**). After smoothing high-resolution predictions over 32 bp, AlphaGenome achieved the highest auPRC for ATAC-seq peak identification (0.769; **Fig. 1b**), significantly exceeding every other model evaluated against ATAC-seq (**Supplementary Table S2a**). Notably, its auPRC decreased to 0.445 without smoothing, highlighting the importance of prediction aggregation and post-processing when evaluating models with high-resolution outputs.

#### Accuracy across promoter-proximal and distal regions

To assess how genomic context influences prediction accuracy, we restricted the analysis to accessible regions and stratified peaks according to their distance from the nearest CAGE-defined transcription start site (TSS). Model performance varied substantially across genomic intervals **(Fig. 1c; Supplementary Table S2b)**. Enigma achieved the highest correlation within proximal promoter regions (0–2 kb; ρ = 0.830), but its performance declined with increasing distance from the TSS (Δρ = 0.272), as did that of ASAP (Δρ = 0.196). In contrast, AlphaGenome, Enformer and Borzoi showed relatively stronger performance at distal regions, consistent with their larger input sequence contexts. Enformer also maintained the most stable performance across genomic distances. Similar trends were observed in GM12878, where AlphaGenome and Borzoi ranked stably among the best-performing models across promoter-proximal and distal intervals in both cell lines. (**Supplementary Fig. S1b**).

#### Distal signal quantification

We next compared predicted and experimental signal intensities at individual ATAC-seq peaks. Five models systematically underestimated experimental signals, with biases ranging from −0.24 to −0.48, whereas ASAP showed no comparable bias (**Fig. 1d; Supplementary Fig. S1c**). Browser tracks further illustrated differences in model performance between promoter-proximal and distal regions **(Fig. 1e)**. At the *SCD* promoter, all six models accurately captured the strong accessibility signal. However, at a weak distal enhancer near *MFSD6*, models with larger input sequence contexts more closely reproduced the experimental signal, whereas ChromBPNet and ASAP showed poor agreement. We further evaluated whether models could preserve the relative signal strengths of neighbouring accessible regions. Within a 67-kb region containing 10 ATAC-seq peaks, Borzoi most closely reproduced the experimental ranking, while AlphaGenome, Enigma and Enformer largely preserved the overall pattern. ChromBPNet and ASAP showed the greatest deviations (**Fig. 1f**).

#### Prediction reliability

To evaluate prediction behaviour outside accessible regions, we examined signal variability in 124 background windows without detectable peaks. ChromBPNet showed significantly greater background fluctuations than the other five models (**Supplementary Fig. S1d–e**). This may reflect its training strategy, which uses peak regions together with a subsampled set of GC-matched non-peak regions rather than genome-wide training data. Thus, caution is warranted when applying ChromBPNet directly to genome-wide accessibility prediction. Finally, we assessed potential training-related effects by comparing in-peak Pearson correlation coefficients (PCCs) between training and held-out regions for each model. Enigma was excluded because a separate held-out set was unavailable. Although most models showed slightly higher correlations in their training regions, the differences were modest (−0.021 to +0.077), and the relative model rankings remained largely consistent **(Supplementary Fig. S1f)**. Thus, training-region effects had limited influence on the overall comparison.

Overall, sequence-to-function models showed distinct strengths in chromatin accessibility prediction depending on the evaluation task and genomic context. AlphaGenome achieved the highest accuracy in genome-wide ATAC-seq peak identification after smoothing, whereas models with larger input sequence contexts, particularly Borzoi and Enformer, performed better at distal signal prediction. These findings highlight the importance of considering prediction resolution, genomic context and background signal variability when selecting models for chromatin accessibility analysis.

### Sequence-only models outperform multimodal models in predicting histone signals

Histone modifications provide complementary information about chromatin regulatory states, but ChIP–seq data are unavailable for many cell types and biological samples. Predicting histone modification signals directly from DNA sequence could therefore help address this limitation. We evaluated four sequence-only models—Enformer, AlphaGenome, Borzoi and Enigma—for their ability to predict H3K4me3, H3K27ac and H3K4me1 signals in GM12878 cells. Enigma does not natively provide predictions for these histone marks in GM12878 and was therefore fine-tuned using a head-only strategy. We also included two multimodal models, EPCOT and SUCCEED, which use both DNA sequence and ATAC-seq data as input.

#### Genome-wide prediction

Across the genome, predictions from six models were strongly correlated with experimental signals (Pearson r = 0.63–0.90), with Enformer ranking first for all three histone marks (**Fig. 2a**).

**Figure 2.**
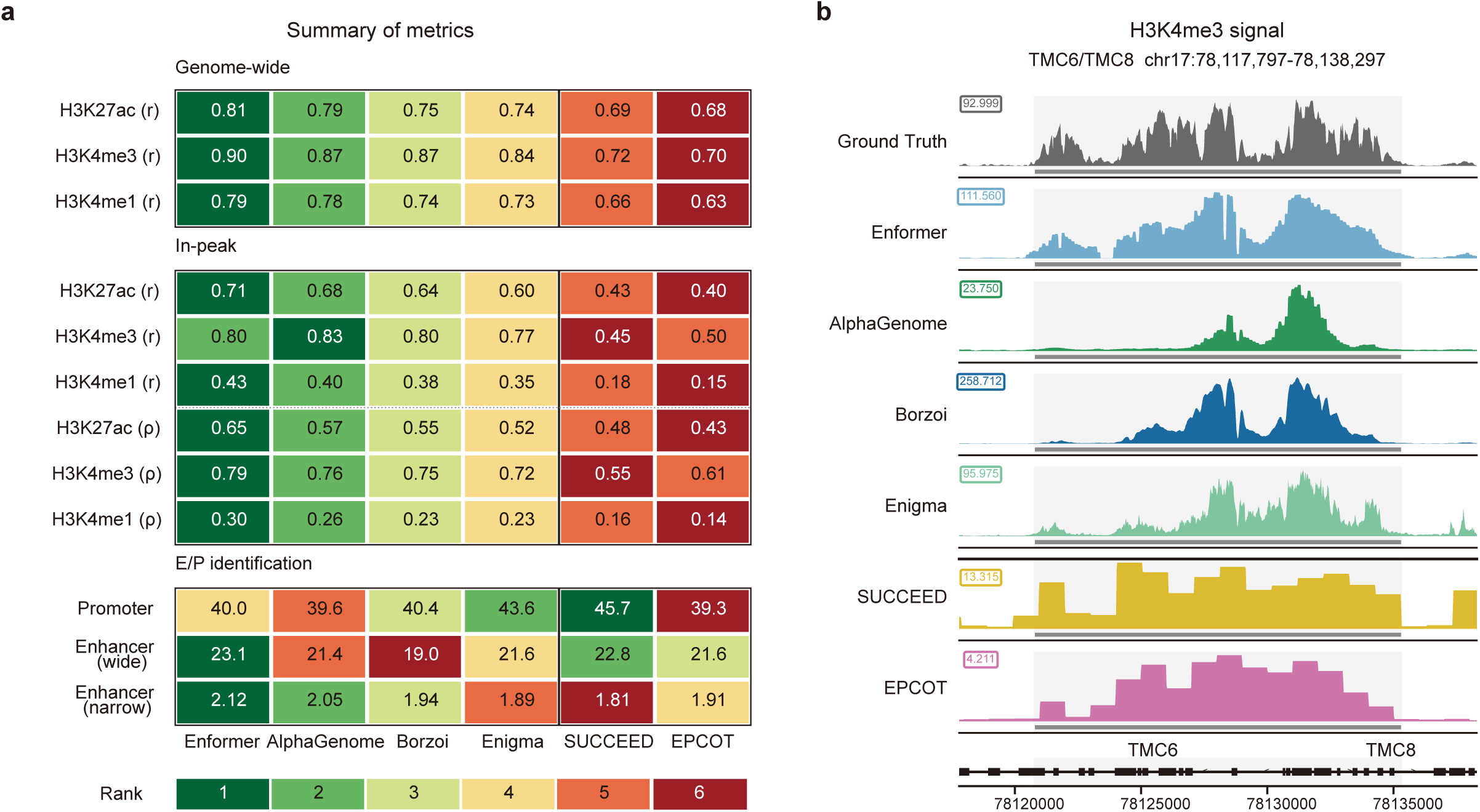
Prediction of histone modifications in GM12878. (**a**) Performance of four sequence-only and two multimodal models on 12 metrics: genome-wide Pearson r, in-peak Pearson r and peak-level Spearman ρ for H3K27ac, H3K4me3 and H3K4me1, and auPRC lift for promoter identification and enhancer identification with wide or narrow negative sets. Colours indicate rank within each row (1, best; 6, worst), and numbers indicate metric values. (**b**) Genome browser tracks showing experimental H3K4me3 signal and predictions from six models at the *TMC6*/*TMC8* locus (chr17:78,117,797–78,138,297). The grey bar marks the ENCODE peak call. Gene annotation is shown at the bottom, with arrows indicating the direction of transcription.

#### Peak-level accuracy

Prediction accuracy generally decreased when the evaluation was restricted to histone-marked peak regions, particularly for the multimodal models. Enformer nevertheless ranked first in five of the six peak-level metrics, based on Pearson and Spearman correlations across the three histone marks. Across all models, H3K4me3 was predicted most accurately, followed by H3K27ac and H3K4me1. The *TMC6/TMC8* locus illustrates these differences in predicting H3K4me3 signal (**Fig. 2b**). Within this approximately 15-kb region, the experimental profile contained multiple subpeaks. All four sequence-only models reproduced the regional signal, although their ability to resolve the local structure varied. By contrast, EPCOT and SUCCEED generated broader, step-like profiles that failed to resolve the individual subpeaks.

#### Promoter/enhancer identification

Differences among models were smaller for promoter and enhancer identification than for quantitative signal prediction. SUCCEED performed comparably to or better than the sequence-only models when inaccessible elements were used as negative controls (enhancer-wide analysis, **Fig. 2a**). This advantage may partly arise because ATAC-seq input provides information about chromatin accessibility, which contributes to the definition of candidate cis-regulatory element (cCRE) classes. However, when accessible non-enhancer elements were used as negative controls (enhancer-narrow analysis), this advantage disappeared: SUCCEED ranked last, whereas Enformer retained the highest performance. These results indicate that the relative performance of multimodal models depends on the choice of negative controls, and that their use of ATAC-seq does not necessarily improve the discrimination of promoters and enhancers from other accessible elements.

### Models excel at different aspects of TF motif understanding

Accurate and sensitive prediction of transcription factor (TF) binding motifs is an important application of sequence-to-function models. Based on a classification of TFs by footprint depth^5^, we selected two TFs from each of three categories: deep-footprinting (CTCF and NRF1), moderate-footprinting (ELK1 and SP1) and shallow-footprinting (NFYB and STAT5A). We evaluated motif understanding at four levels: recognition of complete motifs (motif shuffling), sensitivity to key motif bases (base mutation), prediction of TF footprints and de novo motif discovery from attribution scores (**Fig. 3a**).

**Figure 3.**
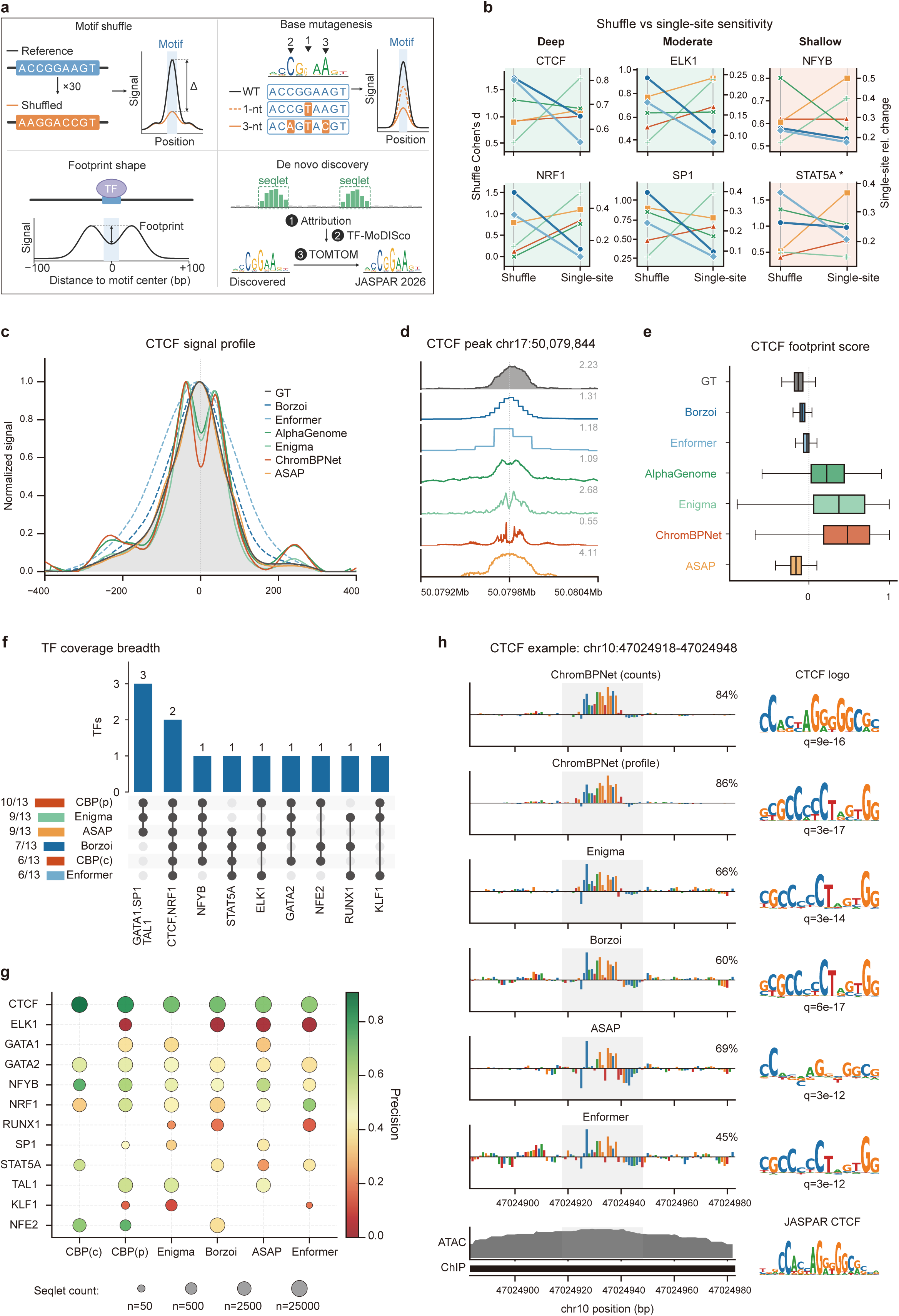
Representation of TF motifs assessed at four levels. (**a**) Schematic of the four analyses: whole-motif shuffling, single-site mutagenesis, footprint shape and de novo motif discovery. (**b**) Whole-motif shuffle sensitivity (left axis; Cohen’s *d*) versus single-site mutation sensitivity (right axis; trimmed-mean relative change at the highest-information-content position) for six TFs, grouped by footprint depth (deep, moderate and shallow). Values are z-scored across the six models within each TF, with dashed lines indicating the six-model mean (z = 0). *ChIP-seq peaks for STAT5A were obtained from a lower-confidence ENCODE tier. (**c**) Aggregate experimental ATAC-seq signals (black) and model predictions within ±400 bp of the centres of high-confidence CTCF sites with nonzero signal across all tracks (n = 36,453). Profiles were normalized and scaled to [0, 1]. (**d**) Signal profiles at a representative strong, isolated CTCF peak (chr17:50,079,244–50,080,444), shown as log1p(signal/p99). Each track is scaled to its own maximum, indicated at right. In **(c)** and **(d)**, AlphaGenome predictions were smoothed using a 32-bp moving average. (**e**) Footprint scores at CTCF motifs for each model and experimental ATAC-seq signal (n = 34,092–37,995, depending on the track). (**f**) Recovery of 13 core K562 TFs by TF-MoDISco across six model configurations. Bottom, combinations of model configurations; top, number of TFs recovered by each combination; left, total number of TFs recovered by each configuration. (**g**) Precision of TF-MoDISco seqlets for each model–TF combination with a TOMTOM match. Dot size indicates the number of seqlets. (**h**) Per-base hypothetical contribution scores of six model configurations at a representative CTCF site (chr10:47,024,918–47,024,948). Grey shading indicates the TF-MoDISco seqlet, and percentages denote the fraction of total absolute contribution scores within the seqlet. Bottom, experimental ATAC-seq signal, CTCF ChIP-seq peak and the canonical CTCF motif.

#### Sensitivity to complete motifs and key bases

When complete motif sequences were shuffled, Borzoi showed the largest effect sizes for CTCF, NRF1, ELK1 and SP1 (Cohen’s d = 0.93–1.66), whereas Enformer and AlphaGenome showed the largest effects for STAT5A (d = 1.66) and NFYB (d = 0.80), respectively (**Fig. 3b**, left axis; raw effect sizes in **Supplementary Fig. S2a**). These changes reflect the sensitivity of model predictions to disruption of the complete motif. Of the 36 TF–model combinations, 33 showed statistically significant changes following motif shuffling; the exceptions were ChromBPNet, AlphaGenome and Enigma for NRF1 (**Supplementary Table S3**). The ranking changed when only the highest-information-content base was mutated. Borzoi and Enformer, which have lower output resolutions (32 and 128 bp, respectively), showed marked decreases in rank, whereas ASAP or Enigma ranked first for each TF (**Fig. 3b**, right axis). A similar pattern was observed following triple-base mutations and in GM12878, where ASAP and Enigma ranked among the top two models for all six TFs tested (CTCF, EGR1, SPI1, IRF4, PAX5 and EBF1) under both single- and triple-base mutations. Enformer consistently ranked last in these analyses (**Supplementary Fig. S2a–c**).

#### Prediction of TF footprints

At CTCF binding sites, aggregated predictions from the bias-corrected ChromBPNet model showed a distinct central reduction in signal at the binding-site summit, consistent with the expected footprint pattern of a deeply binding TF (**Fig. 3c–d**). ChromBPNet achieved the highest footprint score at high-confidence CTCF sites, followed by Enigma and AlphaGenome. ChromBPNet, Enigma, and AlphaGenome also detected minor flanking peaks approximately 230 bp on either side of the peak centre which may reflect the regularly spaced nucleosome arrays that flank bound CTCF sites ^23, 24^. In contrast, Borzoi, Enformer and ASAP showed little evidence of a footprint, resembling the experimental ATAC-seq profile (**Fig. 3e**). The same model ranking was observed at GM12878 CTCF sites (**Supplementary Fig. S2d–e**).

#### De novo motif discovery

We next assessed whether model attribution scores could recover known TF motifs without prior specification. AlphaGenome was excluded because of GPU memory limitations. Across the six model configurations, 6–10 of the 13 core K562 TF motifs were recovered, with the ChromBPNet profile head identifying the largest number (**Fig. 3f; Supplementary Fig. S3**). CTCF and NRF1 were recovered by all configurations, whereas YY1 by none (**Supplementary Table S4**). The proportion of CTCF seqlets overlapping CTCF ChIP–seq peaks ranged from 67% for Enformer to 91% for the ChromBPNet counts head (**Fig. 3g**). At a representative CTCF binding site, the fraction of attribution scores falling within the motif ranged from 84–86% for ChromBPNet to 45% for Enformer (**Fig. 3h**).

Together, these analyses reveal distinct strengths across different aspects of motif understanding. Borzoi and Enformer were most sensitive to disruption of complete motifs, whereas ASAP and Enigma better captured the effects of mutations at individual key bases. ChromBPNet showed the strongest performance in footprint detection and de novo motif discovery, highlighting its ability to resolve spatially localized TF-binding features.

### ASAP and ChromBPNet most reliably capture motif-spacing preferences

Beyond individual motif recognition, sequence-to-function models may help characterize the spacing and orientation preferences of composite TF motifs. We selected two TF pairs with known configurations (**Fig. 4a**): BATF–IRF4 in GM12878, which forms AICE1 (4-bp spacing) and AICE2 (0-bp spacing)^25, 26^, and GATA1–TAL1 in K562, with TAL1 upstream at a reported spacing of 8–11 bp^27, 28^.

**Figure 4.**
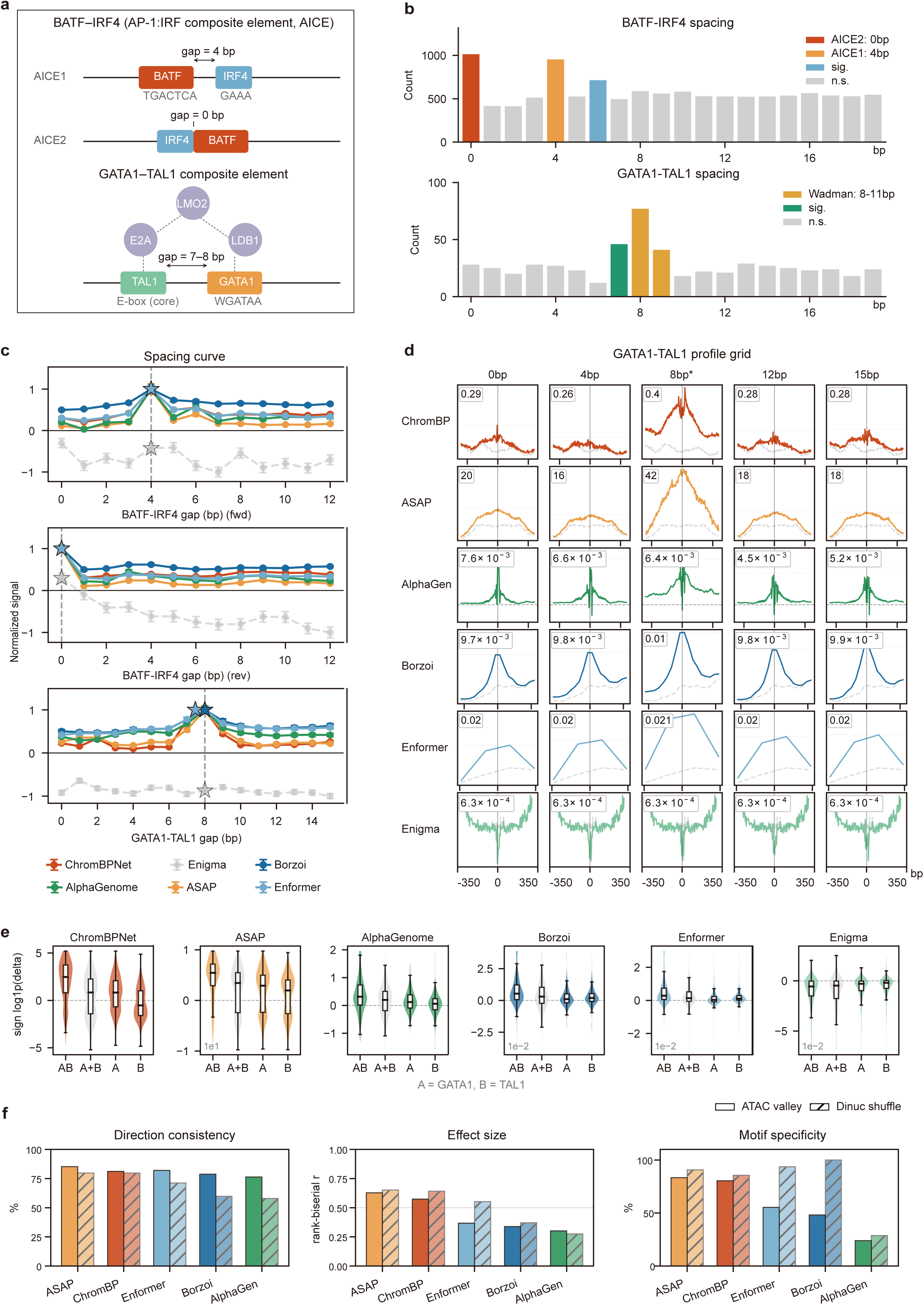
Recognition of composite-element grammar. (**a**) Schematic of the two composite elements, BATF–IRF4 (GM12878) and GATA1–TAL1 (K562). (**b**) Spacing distributions of motif pairs within ChIP-seq peaks, determined by SpaMo. Top, BATF–IRF4 (n = 57,917 peak windows); bottom, GATA1–TAL1 (n = 9,488). Bar height, number of motif pairs at each spacing. Coloured bars indicate significant spacings (corrected *P* < 0.05). (**c**) Predicted responses to synthetic motif-pair insertion in ATAC valley backgrounds (n = 500 sequences). Top to bottom, BATF–IRF4 in AICE1 and AICE2 orientations, and GATA1–TAL1 in the known (TAL1-upstream) orientation. Curves represent trimmed means of insertion-induced changes, scaled per model; error bars, s.e.m. after trimming. Dashed vertical lines and asterisks mark the known spacing. Enigma is shown as a grey dashed line. (**d**) Predicted GATA1–TAL1 signals in the known orientation and ATAC valley background at five spacings (0, 4, 8, 12 and 15 bp; asterisk, 8 bp). Grey dashed lines indicate background signals; coloured lines, joint insertion. AlphaGenome shows the background-subtracted signal smoothed with a 15-bp rolling mean. (**e**) Joint response (AB) versus summed single-motif responses (A + B) and individual responses for GATA1–TAL1 at 8-bp spacing in the known orientation and ATAC valley background (A, GATA1; B, TAL1; n = 500 sequences). *P* values, two-sided paired Wilcoxon signed-rank tests with Holm correction. (**f**) Direction consistency (left), spacing specificity (middle; dotted line, *r* = 0.5) and motif specificity (right; capped at 100%) for five models evaluating GATA1–TAL1 in the known orientation at 8-bp spacing, in ATAC valley (solid) and dinucleotide-shuffled (hatched) backgrounds.

#### Known motif-spacing preferences

ChIP–seq analysis identified significant BATF–IRF4 spacing peaks at 0 and 4 bp (SpaMo *P* = 2.67 × 10⁻¹□□ and 1.55 × 10⁻□□, respectively), consistent with AICE2 and AICE1 (**Supplementary Table S5a**). An additional peak at 6 bp did not match a known configuration. GATA1–TAL1 showed significant enrichment at 7, 8 and 9 bp, peaking at 8 bp (*P* = 1.1 × 10⁻²□), broadly consistent with the reported spacing range (**Fig. 4b; Supplementary Table S5b**). Relative to dinucleotide-shuffled sequences, AICE2, AICE1 and the 8-bp GATA1–TAL1 configurations were enriched 4.2-, 3.3- and 15.6-fold, respectively.

#### Prediction of motif-spacing preferences

We next assessed whether the models could recover these spacing preferences by inserting pairs of motifs at different spacings into 500 background sequences and measuring the resulting changes in predicted signal. ChromBPNet, ASAP, AlphaGenome, Borzoi and Enformer showed maximal responses at the expected spacings for both BATF–IRF4 configurations and canonical GATA1–TAL1 (**Fig. 4c**). In contrast, Enigma showed negative responses for GATA1–TAL1, without a positive peak at the expected spacing. The predicted spacing preference also depended on motif orientation: reversing the GATA1–TAL1 orientation (GATA1 upstream) shifted the maximum response away from 8 bp (**Supplementary Fig. S4a**). Across five representative spacings, the canonical GATA1–TAL1 orientation produced the strongest response at 8 bp (**Fig. 4d**).

#### Superadditive responses and spacing specificity

We further assessed whether the combined response to two motifs (AB) exceeded the sum of their individual responses (A+B). For GATA1–TAL1 at 8-bp spacing, all models except Enigma showed significant superadditivity in both backgrounds (Holm-corrected *P* ≤ 5.3 × 10⁻ in ATAC valley; **Fig. 4e; Supplementary Table S6**). ChromBPNet and ASAP showed the strongest effects (rank-biserial r = 0.64 for both), with AB exceeding A+B in 75.2% and 74.6% of sequences, respectively. Enigma showed no significant difference (r = 0.10, corrected *P* = 0.063). For BATF–IRF4, all six models showed significant superadditivity at both AICE1 and AICE2 spacings (ATAC valley: r = 0.19–0.57 and 0.42–0.85, respectively; **Supplementary Fig. S4b–c**). Among the five models with positive GATA1–TAL1 spacing responses, ASAP and ChromBPNet achieved the highest spacing-specificity scores (0.57–0.65) and motif specificity (≥80%) across both backgrounds (**Fig. 4f**). Enformer and Borzoi were more background-dependent: in dinucleotide-shuffled sequences, their direction consistency decreased, whereas motif specificity increased from approximately 50% to 90% (**Fig. 4f**).

Together, these results indicate that models differ in their ability to capture motif-spacing preferences. ASAP and ChromBPNet showed the most consistent performance across spacing, orientation and sequence backgrounds, whereas Enigma failed to recover the canonical GATA1–TAL1 spacing. These findings support ASAP and ChromBPNet as more reliable models for investigating TF motif-spacing rules.

### Large-receptive-field models outperform in variant effect prediction

Variant effect prediction involves three key questions: whether a variant alters regulatory activity, the direction of this change, and its magnitude. Using K562 MPRA data as ground truth, we evaluated models across three corresponding tasks: effect detection, effect direction and effect size (**Fig. 5a**).

**Figure 5.**
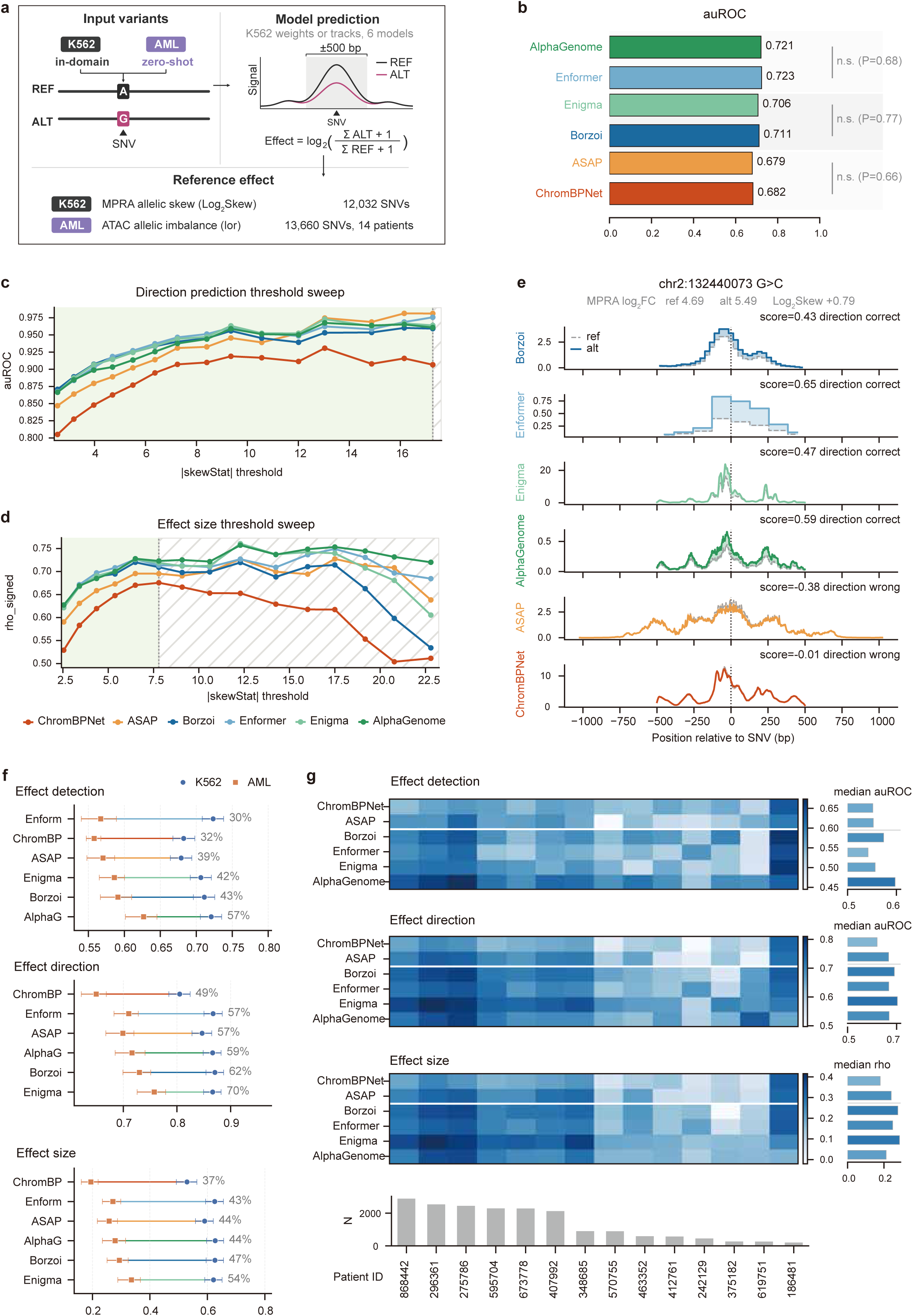
Variant effect prediction in K562 and zero-shot transfer to AML patients. (**a**) Schematic of variant scoring. Predicted REF and ALT accessibility is compared with MPRA allelic skew (Log_2_Skew) in K562 and ATAC-seq allelic imbalance (lor) in AML. (**b**) Effect detection auROC (n = 1,815 emVars and 5,241 non-emVars). Vertical lines indicate model pairs with no significant difference (n.s.); *P* values, paired bootstrap (B = 2,000). (**c**) Effect direction auROC across increasing |skewStat| thresholds. Shading indicates the reliable range; hatched areas, outside it. (**d**) Effect size (ρ_signed) across |skewStat| thresholds. Shading as in (**c**). (**e**) Predicted REF (dashed) and ALT (solid) accessibility at chr2:132440073 G>C. y axes show each model’s native output scale. Score, predicted log2 fold change within ±500 bp of the variant. (**f**) Model performance in K562 and AML. Top to bottom, effect detection auROC, effect direction auROC and effect size (ρ_signed). K562 n as in (**b–d**). Error bars, 95% CIs (paired bootstrap, B = 2,000; AML resampled by patient). Percentages indicate retention relative to K562. (**g**) Per-patient AML performance (14 patients). Top to bottom, effect detection auROC, effect direction auROC and effect size (ρ_signed); rows, models; columns, patients ordered by observation count. Side bars, median across patients. Bottom, SNV–patient observations per patient.

#### Effect detection

We distinguished expression-modulating variants (emVars; 1,815 variants with |Log_2_Skew| > 0.4) from non-emVars (5,241 variants with |Log_2_Skew| < 0.2). auROC values ranged from 0.679 to 0.723 (**Supplementary Fig. S5a**). Paired bootstrap tests separated the models into three tiers, with no significant differences within each tier: Enformer and AlphaGenome ranked highest, followed by Borzoi and Enigma, then ChromBPNet and ASAP (**Fig. 5b**). AlphaGenome also significantly outperformed Borzoi in auPRC (**Supplementary Fig. S5b; Supplementary Table S7a**). This ranking remained stable across different emVar thresholds and when analyses were restricted to variants closer to MPRA peak summits (**Supplementary Fig. S5c-d**). Thus, Enformer and AlphaGenome were the strongest candidates for prioritizing functional variants.

#### Effect direction

Among emVars, we classified 797 as increasing and 1,018 as decreasing regulatory activity. Borzoi, Enformer, Enigma and AlphaGenome showed comparable performance, followed by ASAP and ChromBPNet; the same ranking was observed using balanced accuracy, F1 score and MCC (**Supplementary Fig. S5e–h**). As the analysis was restricted to variants with more confidently measured allelic effects (ranked by |skewStat|), auROC increased across all models, reaching 0.96–0.98 for the top four models at N = 75 (**Fig. 5c**). These four models remained statistically indistinguishable.

#### Effect size

The ranking was consistent with that for effect direction: Borzoi, Enformer, Enigma and AlphaGenome showed comparable correlations (ρ_signed), followed by significantly lower performance from ASAP and ChromBPNet (**Supplementary Table S7a**). Even at the boundary of the reliable prediction range (N = 419), the top four models remained statistically indistinguishable (*P* (A > B) = 0.21–0.79). ASAP and ChromBPNet remained significantly lower, although their gap to the top four narrowed relative to the full set (**Fig. 5d**). For example, the variant chr2:132440073 G>C increased regulatory activity in the MPRA (Log_2_Skew = +0.79), and all four top-ranked models predicted the same direction of effect. ASAP predicted the opposite direction, whereas ChromBPNet predicted almost no change (**Fig. 5e**).

We next evaluated the same three tasks in GM12878 using allelic imbalance in ATAC-seq reads as ground truth (**Supplementary Fig. S5i-k; Supplementary Table S7b**). ChromBPNet and ASAP again ranked lowest. Among the other four models, AlphaGenome performed best in effect detection (auROC = 0.722 versus 0.628–0.679 for the others), whereas Enigma outperformed Borzoi and Enformer in both effect direction and effect size. Together, these results identify Enformer, AlphaGenome, Borzoi and Enigma as the stronger candidates for variant effect prediction, although their relative performance depends on the cell type and prediction task. ChromBPNet and ASAP consistently ranked lower across both cell lines and all three tasks.

### Transferability of sequence-to-function models from K562 cells to AML patient samples

To assess whether models trained in cell lines generalize to clinical samples, we evaluated all six models without retraining using ATAC-seq allelic imbalance from 14 AML patients as ground truth and compared their performance with that in K562 (**Fig. 5a**). Quality control revealed substantial deviations from the expected 0.5 allele fraction at heterozygous sites in some patients (**Supplementary Table S8**). Filtering these sites based on WGS allele fractions reduced the 95th percentile of |lor| from 3.50 to 1.15 and decreased the positive set from 6,626 to 4,571 variants. Because variants from the same patient are not independent, we used paired bootstrap tests with patients as the resampling unit for all model comparisons.

For effect detection, variants were classified as positives or negatives based on thresholds determined from the distribution of |log odds ratios (lor)| (**Supplementary Fig. S6a**). All models performed worse in AML than in K562, retaining 30–57% of their K562 performance for effect detection, 49–70% for effect direction and 37–54% for effect size (**Fig. 5f**). AlphaGenome ranked first in effect detection (auROC = 0.627), significantly outperforming the other models. Borzoi and Enigma formed the second tier, followed by ASAP, Enformer and ChromBPNet (**Supplementary Table S7c**). For effect direction and effect size, the six models showed the same ranking: Enigma performed best, followed by Borzoi, AlphaGenome and Enformer, ASAP, and ChromBPNet. All pairwise differences were significant except between AlphaGenome and Enformer. Thus, the four models that showed comparable performance in K562 were clearly differentiated in AML, with only AlphaGenome and Enformer remaining statistically indistinguishable for effect direction and effect size. These rankings were largely stable across alternative |lor| thresholds (**Supplementary Fig. S6b–d**).

Because pooled analyses can be dominated by patients with more variants, we also evaluated model performance separately for each patient. The pooled rankings were generally preserved: AlphaGenome ranked first for effect detection in 11 of 14 patients, whereas Enigma ranked first for effect direction and effect size in 10 and 9 patients, respectively (**Fig. 5g**). Nevertheless, performance varied considerably across patients.

Together, these results show that models with comparable performance in cell lines can differ substantially in their generalizability to AML patient samples. AlphaGenome performed best in effect detection, whereas Enigma was the strongest model for predicting effect direction and size. These rankings were robust to alternative thresholds and were largely reproduced in individual patients.

### Sequence features distinguish regions of shared model success and failure

Beyond identifying the best-performing models for specific tasks, it is important to determine where their predictions can be trusted. We therefore examined whether prediction errors were shared across models and whether regions of common success or failure had distinct sequence and experimental features. Among 77,048 K562 peaks supported by both ATAC-seq and DNase-seq, we calculated prediction accuracy for each model at individual peaks (**Fig. 6a**). Peaks in the bottom 25% for all six models were classified as the universal failure group (n = 1,685), whereas those in the top 25% for all six were classified as the universal success group (n = 902). Both groups were distributed across all autosomes, with no apparent chromosomal clustering (**Fig. 6b**).

**Figure 6.**
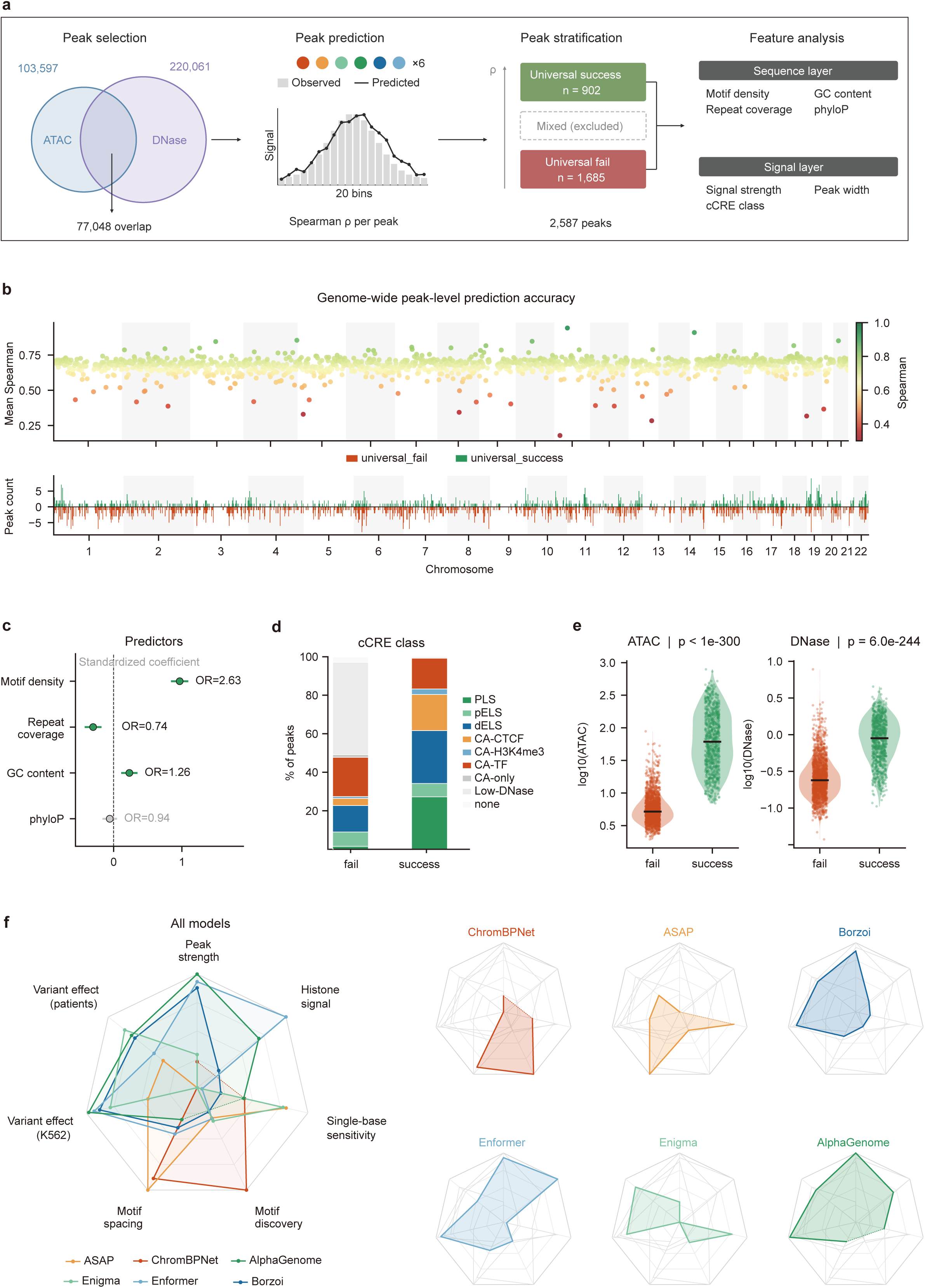
Sequence features of peaks on which all models fail, and model capability profiles. (**a**) Schematic of the failure-region analysis. (**b**) Genome-wide distribution of prediction accuracy (n = 77,048 peaks; 2-Mb windows, chr1–22). Top, mean per-peak Spearman ρ of the six models in each window; bottom, numbers of *universal_fail* (red, downward) and *universal_success* (green, upward) peaks per window. (**c**) Standardized coefficients (95% CIs) from logistic regression of group membership (*universal_success*, n = 902; *universal_fail*, n = 1,685) on four z-scored sequence features. Labels indicate odds ratios per s.d.; grey, *P* > 0.05. (**d**) cCRE class composition of *universal_fail* and *universal_success* peaks. (**e**) Observed signal strength in the two groups. Left, ATAC-seq; right, DNase-seq (log10 scale). Black bars, median; *P* values, two-sided Mann–Whitney U test. (**f**) Capability profiles of the six models. Left, all models overlaid; right, one model per panel, with the others in grey. Each axis represents one analysis; all axes use K562 except Histone (GM12878). Within each sub-task, values are min–max scaled across models (0, lowest; 1, highest) and averaged across sub-tasks within each axis. Blank axes indicate analyses not evaluated (Histone for ChromBPNet and ASAP; Motif discovery for AlphaGenome).

We next used logistic regression to identify sequence features associated with group membership, including GC content, repeat coverage, motif density and phyloP conservation (**Fig. 6c**). Collinearity among these features was low (all variance inflation factors < 1.5), and the model explained a modest proportion of the variation (McFadden pseudo R² = 0.190; **Supplementary Table S9**). Motif density showed the strongest association with universal success (OR = 2.63, 95% CI 2.35–2.94 per standard deviation), whereas repeat coverage and GC content had smaller but significant effects. PhyloP conservation was not significant, including when assessed using alternative conservation metrics. Adding peak width did not improve model fit (**Supplementary Table S9**).

The two groups also differed markedly in experimental signal strength and regulatory annotation. Low-DNase peaks accounted for 50.8% of the failure group but only 0.8% of the success group, and the failure group contained more regions without cCRE annotations (**Fig. 6d**). Median ATAC-seq signal intensity was substantially lower in the failure group than in the success group, with similarly pronounced differences in DNase-seq signal (**Fig. 6e**). Because the groups were defined by prediction accuracy, these signal differences are descriptive and do not establish the causes of model failure.

Together, these analyses show that regions of shared model failure are distributed across the genome and are associated with lower motif density and weaker experimental signals. Although sequence features partially distinguish regions of shared success and failure, weak chromatin accessibility signals are a prominent characteristic of regions poorly predicted by all six models. Predictions in such regions should therefore be interpreted with caution, irrespective of the model used.

Based on these findings, we provide task-specific recommendations by summarizing each model’s strengths and limitations (**Fig. 6f**; **Table 1; Supplementary Table S10**). This task-dependent performance is consistent with a recent review suggesting that differences among models reflect the cumulative effects of design and implementation choices rather than inherent advantages of any particular architecture^1^.

**Table 1.** Recommended models by prediction task. Dots mark the best-performing model for each sub-task and any model not significantly different from it (Methods). Blank, not recommended or not evaluated (histone marks, ChromBPNet and ASAP; motif discovery, AlphaGenome).

| **Task** | **Borzoi** | **Enformer** | **AlphaGenome** | **Enigma** | **ChromBPNet** | **ASAP** |
|---|---|---|---|---|---|---|
| **Chromatin accessibility** |  |  |  |  |  |  |
| Peak calling |  |  | ● |  |  |  |
| Peak strength |  |  | ● |  |  |  |
| **Histone marks** |  |  |  |  |  |  |
| Histone signal |  | ● |  |  |  |  |
| **Motif & grammar** |  |  |  |  |  |  |
| Motif shuffle | ● | ● |  |  |  |  |
| Single-nt sensitivity |  |  |  | ● |  | ● |
| TF footprint |  |  |  | ● | ● |  |
| Motif discovery |  |  |  |  | ● |  |
| Composite spacing |  |  |  |  | ● | ● |
| **Variant effect (K562)** |  |  |  |  |  |  |
| Effect detection |  | ● | ● |  |  |  |
| Effect direction | ● | ● | ● | ● |  |  |
| Effect size | ● | ● | ● | ● |  |  |
| **Variant effect (AML)** |  |  |  |  |  |  |
| Effect detection |  |  | ● |  |  |  |
| Effect direction |  |  |  | ● |  |  |
| Effect size |  |  |  | ● |  |  |

## Discussion

Our results demonstrate that no single model consistently outperforms the others across tasks, even within the same broad application category. For example, Borzoi and Enformer were most sensitive to complete motif disruption, ASAP and Enigma better captured the effects of mutations at individual motif bases, and ChromBPNet performed best in footprint detection and de novo motif discovery. These findings underscore the importance of selecting models according to the specific biological task rather than assuming that performance in one application predicts performance in another.

Model performance was also associated with architectural characteristics. High-resolution models performed better in single-base perturbation and footprint analyses, whereas ChromBPNet and ASAP, which have the shortest input contexts, consistently ranked lowest in variant effect prediction across both cell lines. Although these associations do not establish a direct relationship between architecture and performance, they may help guide initial model selection. Ultimately, performance likely reflects the combined effects of model architecture, training data and prediction objectives.

Evaluation in AML patient samples further revealed that models with comparable performance in K562 could be clearly distinguished in clinical samples. This difference may reflect both the biological complexity of patient samples and the distinct experimental references used in the two settings (MPRA in K562 and ATAC-seq allelic imbalance in AML). These findings highlight the importance of evaluating models in the biological context in which they are intended to be applied.

In addition to predictive performance, computational efficiency is an important consideration for practical applications. ASAP and Enigma offer relatively fast inference, whereas AlphaGenome has comparatively high GPU memory requirements^8, 19, 20^. Thus, lightweight models may be preferable for repeated genome-wide analyses or resource-constrained applications, even when their predictive accuracy is not the highest.

We adopted several strategies to improve the comparability of models with different input lengths, output resolutions and training configurations. These included evaluating models on common sets of peaks and variants, comparing signal intensity at the peak level, ranking variants by effect size relative to its standard error when assessing increasingly stringent subsets, and using paired bootstrap tests to identify statistically supported differences. For patient-level analyses, patients rather than individual variants were treated as the resampling unit to account for within-patient dependence. Nevertheless, cross-model comparisons remain subject to differences in training and test partitions. Rankings on model-specific held-out regions were generally consistent with the main results, although Enigma could not be evaluated in this way because its distilled model was trained on all available data. These considerations provide a framework for evaluating future sequence-to-function models.

Several limitations should be considered. First, our evaluation was restricted to hematopoietic cell types, and some models have training data enriched for blood and immune cells. Histone modification prediction was assessed only in GM12878, a cell type represented in the training data of all compared models. Thus, these results do not establish performance in unseen cell types. Second, different experimental assays were used as ground truth. In K562, extensive copy-number variation and aneuploidy precluded reliable allelic imbalance analysis, so MPRA was used to evaluate variant effects. However, MPRA measures reporter activity outside the endogenous chromatin context. In GM12878, ATAC-seq allelic imbalance provided a complementary reference. In addition, Borzoi and Enformer predict accessibility using DNase-seq tracks, whereas our reference data were generated by ATAC-seq; differences between these assays may affect their apparent performance. Bias-corrected ChromBPNet predictions were also compared with uncorrected experimental ATAC-seq signals, potentially affecting signal-level comparisons. Third, the AML cohort was limited in size and showed substantial inter-patient heterogeneity. Future studies should extend this evaluation to larger and more diverse patient cohorts, additional variant classes such as indels, and variants outside accessible peak regions. For model development, incorporating direct measurements of variant effects from MPRA and CRISPR perturbation experiments, together with more diverse individual genomes, may improve predictions in patient-specific contexts.

Ultimately, sequence-to-function models could provide the molecular layer of future virtual-cell systems by linking individual DNA sequences to regulatory activity and cellular responses to genetic or environmental perturbations ^29, 30^. Our systematic evaluation provides a basis for selecting and improving these models. Achieving reliable variant effect prediction in patient samples and improving performance in weak-signal regions will be essential steps towards their broader application in clinical research.

## Methods

### Model overview

We evaluated six sequence-only models for predicting chromatin accessibility (ATAC-seq/DNase-seq) and included two additional multimodal models for histone signal prediction. Models were classified as sequence-only or multimodal (DNA sequence plus ATAC-seq) according to their input features. Model details are provided in **Supplementary Table S1**. Pretrained weights for ChromBPNet, Enigma, Borzoi, Enformer and AlphaGenome were obtained from the respective authors’ releases (GitHub, Zenodo, Kaggle, Hugging Face or ENCODE). As pretrained ASAP weights were unavailable for the cell lines studied, we trained ASAP using the authors’ code and the same training data as ChromBPNet. For ChromBPNet, we used the bias-corrected model, which accounts for Tn5 sequence bias and is recommended by the authors for downstream analyses. All analyses were performed using two NVIDIA RTX 5880 Ada Generation GPUs.

Unless otherwise specified, model comparisons were performed using paired bootstrap tests (2,000 resamples). A difference was considered significant when the bootstrap probability that model A outperformed model B was below 0.05 or above 0.95. For each task, we identified the best-performing model and any other models not significantly different from it.

### Chromatin accessibility benchmark

We evaluated genome-wide (chromosomes 1–22) predictions from all six models. For each model, predictions at the edges of the input window were discarded, and the remaining central regions were tiled without overlap. Borzoi and Enformer, which predict DNase-seq signals, were evaluated against K562 DNase-seq data for peak identification; the other four models were evaluated against ATAC-seq data. Because experimental ATAC-seq signals retain Tn5 sequence bias, whereas bias-corrected ChromBPNet predictions do not, this difference was considered when interpreting signal-level comparisons.

For peak identification, we calculated auROC and auPRC using 3.3 million randomly sampled genomic positions: 300,000 within peaks and 3 million outside peaks. Sampling was performed separately for the ATAC-seq and DNase-seq reference datasets. Blacklisted and low-mappability regions, as well as positions not predicted by all six models, were excluded. Predictions from models with output resolution finer than 32 bp (ChromBPNet, ASAP, Enigma and AlphaGenome) were smoothed using a 32-bp sliding window before evaluation. Differences in auPRC between models evaluated against the same reference were assessed using paired bootstrap resampling of 1-Mb genomic blocks. Peak-level correlations used ATAC-seq as the reference for all six models and were restricted to peaks predicted by every model. We calculated Spearman’s rank correlation (ρ), Pearson’s correlation (r), mean absolute error (MAE) and bias between predicted and experimental signals. MAE and bias were calculated as:

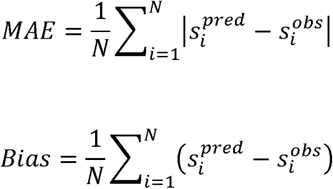

where 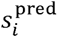 and 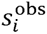 are the normalized predicted and observed signals at peak i, and N is the number of peaks. Negative bias indicates underestimation.

The peaks were stratified based on the distance from the summit to the TSS, categorized as promoter (<2 kb), proximal enhancer (2-10 kb), distal enhancer (10-50 kb), and very distal enhancer (>50 kb). Predicted signals were normalized using log1p transformation and the 99th percentile (p99), and representative genomic regions were selected for visualization.

To compare the relative ranking of peaks within genomic regions, we screened windows of up to 150 kb containing 5–10 ATAC-seq peaks. We retained windows in which all six models achieved a within-window Spearman’s ρ > 0.5, at least one peak had a normalized signal ≥2.0, and the median normalized signal was > 0.7. Among these, we selected the window with the largest difference in mean ρ between the long-context models (Borzoi, Enformer and AlphaGenome) and ChromBPNet/ASAP. Within the selected window, peaks were ranked separately by experimental signal and by each model’s predicted signal, and ranks were scaled to the [0, 1] range. ChromBPNet peak-only predictions were used for this analysis.

To assess background signal variability, we sampled 124 peak-free 20-kb windows across chromosomes 1–22, excluding ATAC-seq peaks, the ENCODE blacklist, and UMAP low-mappability regions (mean ATAC-seq signal < 0.01). All windows were predicted by the six models. Predictions were rebinned to 128 bp, normalized by each model’s genome-wide 99th-percentile signal, and summarized by their standard deviation per window. All 15 model pairs were compared using two-sided paired Wilcoxon signed-rank tests with Holm correction.

To assess training data effects, each model was evaluated in its own held-out and training regions. Borzoi and AlphaGenome shared 6,147 test windows, Enformer used an independent test split, and ChromBPNet and ASAP held out chromosomes 1, 3, and 6. Training regions comprised autosomal regions outside each model’s held-out set. Pearson correlations within ATAC-seq peaks were calculated separately for each region.

### Histone modification benchmark

We evaluated H3K27ac, H3K4me3 and H3K4me1 ChIP-seq signals in GM12878 using Enformer, Enigma, Borzoi and AlphaGenome. Enigma was fine-tuned using the head-only approach (**Supplementary Table S11**). We also included the multimodal models SUCCEED and EPCOT, which use ATAC-seq as an auxiliary input. All models were evaluated at a common 128-bp resolution with signal normalization (log1p + p99), restricting comparisons to regions predicted by all models. Predictions were compared with experimental signals genome-wide (Pearson r across 128-bp bins on chr1–22) and within peaks (Pearson r across bins within ChIP-seq peaks and Spearman ρ between mean predicted and experimental peak signals across peaks). Because EPCOT predicts at 1-kb resolution, which is not evenly divisible into 128-bp bins, its predictions were rebinned using an overlap-weighted approach.

To assess promoter and enhancer identification, we defined two binary classification tasks using ENCODE v4 cCRE annotations (PLS, dELS, Low-DNase, CA-H3K4me3, CA-CTCF, CA-TF and CA-only)^31^. For promoter identification, PLS elements were positives and Low-DNase elements negatives, with predicted H3K4me3 signal (H3K4me3_norm) as the classification score. For enhancer identification, dELS elements with H3K4me3 Z-scores ≤ 1.64 were positives, with predicted H3K27ac signal (H3K27ac_norm) as the classification score. Two negative sets were used for enhancer identification: a wide set comprising all Low-DNase elements and a narrow set comprising accessible non-enhancer elements (CA-H3K4me3, CA-CTCF, CA-TF and CA-only). Performance was quantified as auPRC lift over the random baseline:

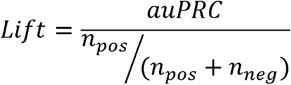

where *n_pos_* and *n_neg_* denote the numbers of positive and negative samples, respectively.

### TF motif analysis

Model performance in TF motif identification was evaluated at four levels: whole-motif sensitivity, single-nucleotide sensitivity, TF footprints and de novo motif discovery. TF motifs were obtained from JASPAR2026 (JASPAR2026.meme) and scanned using FIMO (*P* < 10⁻³)^32, 33^, within ±200 bp of each peak summit. The lowest-*P*-value hit per peak was retained, and sites were ranked by PWM score for subsequent shuffling and point-mutation analyses.

To assess whole-motif sensitivity, the top 100 motif hits per TF were shuffled while preserving dinucleotide composition (30 shuffles per site) (**Supplementary Table S3a**). Predicted signals within a 128-bp window centred on the motif were compared between reference and shuffled sequences, with the effect defined as *Δ* = *ref* – *mean (shuffled)*. To control for nonspecific sensitivity to sequence perturbation, an equal-length control region 10 bp downstream of the motif (reference coordinates) was shuffled identically and scored within the same motif-centred window (Δ_control). Effect size was measured using Cohen’s d, calculated as *mean*(*Δ*)/*s*. *d*. (Δ) across motif sites, and computed in the same way for Δ_control (**Supplementary Table S3b**), and significance was assessed using the Wilcoxon signed-rank test. We also recorded the fraction of shuffled sequences in which the motif was re-formed.

For single-nucleotide sensitivity, we mutated the position with the highest information content (IC), or the three highest-IC positions, and compared predicted signals. IC was calculated as 2-*H*, where *H=-Σplog_2_p*. Sensitivity was quantified as the relative change 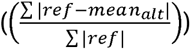 and summarized using a 10% trimmed mean across peaks to limit inflation from low-baseline signals.

For CTCF footprint analysis, high-confidence ChIP-seq peaks on chr1-22 outside blacklisted regions were used. Aggregate profiles were generated within ±400 bp of peak centres, restricted to peaks with nonzero signal across all tracks. Each profile was normalized to its maximum, averaged across peaks, baseline-subtracted using the outer 100 bp on each side and scaled to [0, 1]. Footprint scores were calculated within ±150 bp of the best FIMO motif hit (*P* < 10⁻³) identified within ±200 bp of each peak centre, defined as:

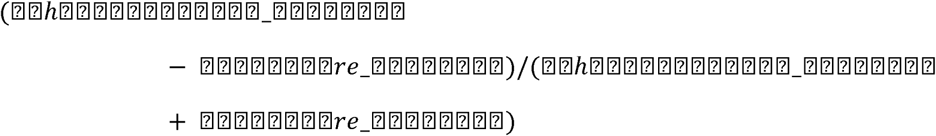

using centre and shoulder windows of ±20 bp and 25–55 bp, respectively. Sites with no signal were excluded separately for each track.

Finally, TF-MoDISco was used for de novo motif discovery to assess whether nucleotide-level attributions could recover known motifs^4^. Attribution scores were generated for 30,000 randomly sampled K562 ATAC-seq peaks using DeepLIFT for ChromBPNet (counts and profile heads separately), integrated gradients for ASAP, and input gradients for Enigma, Borzoi and Enformer^34, 35^. After excluding sequences containing N bases, TF-MoDISco was applied to the central 500 bp of each sequence (−w 500, −n 100,000), following Grover et al^19^. Discovered patterns were matched to JASPAR2026 using TOMTOM for 13 core K562 TFs (CTCF, ELK1, GATA1, GATA2, NFYB, NRF1, RUNX1, SP1, STAT5A, YY1, TAL1, KLF1 and NFE2)^36^. Because attribution-derived short patterns rarely achieved q < 0.05 even for known motifs, the q-value threshold was relaxed to 0.5. Patterns matching a heterodimer motif containing the core TF were counted as recovery of that TF (**Supplementary Table S4**). Model precision was additionally assessed as the fraction of seqlets overlapping ChIP-seq peaks of the corresponding TF.

### Regulatory grammar analysis

We used synthetic motif insertion to assess whether models capture composite TF binding-site grammar, i.e., how predicted responses depend on motif orientation and spacing. Two composite elements were studied: BATF–IRF4 in GM12878 and GATA1–TAL1 in K562, using ChIP-seq peaks and background sequences from the respective cell lines.

Motifs were defined using JASPAR2026 consensus sequences: BATF (MA1634.2) and GATA1 (MA0035.5), both 7 bp; the IRF4 4-bp half-site GAAA; and the 6-bp TAL1 E-box core (positions 3–8 of MA0091.2, CAGATG)^25, 26^. Spacing denotes the number of bases between motifs. Because the GATA1 motif includes a flanking base facing TAL1, spacings are 1 bp shorter than those reported by^27^.

To characterize genomic motif spacing, SpaMo was applied to ±200-bp summit-centred windows from all BATF and IRF4 peaks (n = 57,917) and co-bound GATA1–TAL1 peaks (n = 9,488)^37^. SpaMo tested enrichment of motif pairs across spacing and orientation using one-sided binomial tests with Bonferroni correction (corrected *P* ≤ 0.05). Margins were 30 bp for BATF–IRF4 and 25 bp for GATA1–TAL1, with 1-bp bins. To account for sequence composition, each window set was dinucleotide-shuffled 100 times (fasta-dinucleotide-shuffle), and SpaMo was rerun using identical parameters; motif-pair counts at each spacing and motif order were compared with shuffled means.

For synthetic insertion, 500 1-kb background sequences were sampled per TF pair. ATAC valley sequences were selected from windows with mean ATAC-seq signal below the 5th percentile of 20,000 randomly sampled windows, excluding sequences containing N bases or target motifs within ±30 bp of the centre. Dinuc-shuffle sequences were generated by dinucleotide-shuffling the same ATAC valley sequences. Sequences were padded with N to each model’s input length, and motifs were inserted symmetrically around the centre at spacings of 0–12 bp (BATF–IRF4) or 0–15 bp (GATA1–TAL1), in both orientations. For GATA1–TAL1, rev represents the known configuration and fwd serves as an orientation control. Single-motif insertions and scrambled-motif controls were also generated. The score was the sum of predicted accessibility in linear scale within ±128 bp of the centre (at least one output bin on each side), and the insertion effect was defined as *Δ = score*(*inserted*) – *score (background*), where the background score was computed from the same sequence without insertion. Spacing curves represent the 2.5% trimmed mean of Δ across sequences, normalized to each model’s maximum absolute response.

Superadditivity was assessed by comparing the joint response (AB) with the sum of individual responses (A+B) at selected spacings (BATF–IRF4: 4 bp fwd and 0 bp rev; GATA1–TAL1: 8 bp rev) using two-sided paired Wilcoxon signed-rank tests on Δ values on the original prediction scale, with Holm correction across 36 tests (3 configurations × 2 backgrounds × 6 models). Effect size was measured using the matched-pairs rank-biserial correlation of *AB* - (*A+B*), *r* = (*R^+^ - R^-^*)/(*R^+^ + R^-^*), where *R^+^* and *R^-^* are the sums of ranks of positive and negative differences, excluding zero differences.

For GATA1–TAL1 at 8 bp rev, models were additionally compared by direction consistency (percentage of sequences with Δ > 0), spacing specificity (matched-pairs rank-biserial correlation between Δ at 8 bp and 15 bp, paired by background sequence), and motif specificity, defined as:

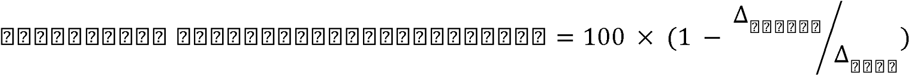

where Δ_scr is the larger trimmed-mean response after scrambling either motif and Δ_AB is the joint-insertion response, capped at 100%. Enigma was excluded because its responses were negative across all scanned spacings.

### Variant effect prediction

We evaluated SNV effect prediction against allelic regulatory activity measured by K562 MPRA^38^. MPRA variant coordinates were lifted over from hg19 to hg38 with UCSC liftOver. We retained 12,032 SNVs overlapping K562 ATAC-seq narrowPeaks within ±200 bp of peak summits. Predicted effects were calculated as the log2 ratio of ALT to REF accessibility summed across ±500 bp, with a pseudocount of 1. ChromBPNet, Enigma, Borzoi and Enformer predictions were averaged across forward and reverse-complement inputs, whereas AlphaGenome and ASAP were evaluated on the forward strand. All models were evaluated on the same variants.

Three tasks were defined. For effect detection, positives were emVars (expression-modulating variants with allelic-effect FDR < 0.1, as defined by Siraj et al.) with |Log_2_Skew| > 0.4, and negatives were non-emVars with |Log_2_Skew| < 0.2^38^. Absolute predicted effects were evaluated by auROC and auPRC. For effect direction, emVars with Log_2_Skew > 0.4 or < −0.4 were evaluated using signed predictions, with auROC, balanced accuracy, F1 and MCC calculated by classifying positive predictions as upregulation. For effect size, Spearman correlation (ρ_signed) between signed predictions and Log_2_Skew was calculated across all emVars. Variants were resampled for model comparisons, with all 15 model pairs tested per task.

Three sensitivity analyses assessed robustness to variant selection. For effect detection, variants were progressively restricted by distance to peak summits (four cutoffs; **Supplementary Fig. S5d**), and the positive threshold was varied from |Log_2_Skew| > 0.30 to > 0.60 (**Supplementary Fig. S5b–c**). For effect direction and size, emVars were ranked by |skewStat| (Log_2_Skew divided by its standard error), and the top N variants were evaluated across 15 geometrically spaced cutoffs. Cutoffs were considered reliable when bootstrap standard errors were ≤ 0.05 for all models (auROC for direction; ρ_signed and Spearman correlation of absolute values for size), yielding minimum N values of 75 for direction (consistent with the Hanley–McNeil approximation) and 419 for size^39^. Pairwise comparisons were performed at all reliable cutoffs for direction and at N = 419 for size.

Parallel analyses were performed in GM12878 using allelic imbalance in WASP-processed ATAC-seq reads as the reference^40^. Heterozygous SNVs were obtained from phased ENCODE genotype calls. Among heterozygous sites with ≥30 ATAC-seq reads, 99.2% had reads from both alleles, obviating the WGS allele-balance filter used for AML (see below). After CNV annotation, restriction to autosomes and intersection with ATAC-seq peaks, 17,023 SNVs were retained, of which 15,828 within ±200 bp of peak summits were analysed.

### AML zero-shot (domain shift)

We evaluated zero-shot performance in 22 AML patients with matched WGS and ATAC-seq, using K562-trained weights for ChromBPNet and ASAP and K562 accessibility tracks for the other four models, without fine-tuning. Five patients with low WGS coverage and three with discordant ATAC-seq allelic counts and WGS genotypes were excluded, leaving 14 patients (**Supplementary Table S8**).

Heterozygous SNVs were called from WGS (PASS, biallelic, DP ≥ 20, GQ ≥ 20), excluding per-patient CNV/LOH segments, GIAB difficult regions, recurrent pericentromeric artifacts and ENCODE blacklist regions^41–43^. To minimize spurious allelic imbalance from genotyping errors, sites with WGS alt-allele fractions significantly deviating from 0.5 (two-sided binomial test, *P* < 0.01) were also excluded^44^. Reference mapping bias was corrected using WASP ^40^. For SNVs with ≥20 reads, allelic effects were quantified as:

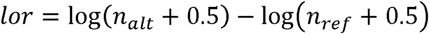

where n_alt and n_ref are the numbers of ATAC-seq reads supporting the alternative and reference alleles, respectively. Heterozygous SNVs within patient-specific MACS2 peaks and ±200 bp of peak summits were evaluated^45^, with patient–variant observations as the unit of analysis. The three tasks followed the GM12878 framework, using |lor| > 0.75 versus |lor| < 0.1 for effect detection, the sign of lor for direction classification among imbalanced variants, and |lor| > 0.4 for effect-size evaluation, giving 18,733 observations (13,660 unique SNVs) in total.

Cross-domain performance was compared using auROC and Spearman ρ, which are independent of the scales of Log_2_Skew and lor. Retention in AML relative to K562 was calculated as (*AML* - 0.5) / (*K562* - 0.5) for auROC and AML/K562 for ρ. For model comparisons, patients were resampled with replacement (14 patients per resample), retaining all observations from each sampled patient.

### Spatial failure mode analysis

We analysed 77,048 K562 ATAC-seq narrowPeaks on chr1–22 overlapping DNase-seq peaks, with valid accuracy values for all six models. Full peak intervals were divided into 20 bins, and per-peak accuracy was assessed by Spearman correlation. Based on model-specific accuracy percentile cutoffs, peaks in the top 25% across all six models were classified as *universal_success*, and those in the bottom 25% as *universal_fail*.

Candidate explanatory variables comprised sequence features (GC content, repeat coverage, motif density and phyloP conservation) and signal features (observed signal strength, peak width and cCRE class). Motif density was defined as the number of motifs with at least one FIMO match (*P* < 10⁻), and phyloP conservation as the mean phyloP100way score across the peak. Signal strength was the mean ATAC-seq or DNase-seq bigWig signal over the peak. The four sequence features were z-scored and jointly modeled using logistic regression, with *universal_success* versus *universal_fail* as the outcome; odds ratios were reported per standard deviation. Multicollinearity was assessed using variance inflation factors (VIF), with VIF > 5 indicating potential collinearity. Sensitivity analyses used alternative phyloP summaries (90th percentile or fraction of bases with phyloP > 2). Peak width was additionally included to assess its contribution beyond sequence features. Signal strength was excluded from regression because of quasi-complete separation and unreliable coefficient estimates, and was instead compared between groups using a two-sided Mann–Whitney U test. ENCODE v4 cCRE class composition was compared between groups using a chi-square test ^31^.

## Author Contributions

Conception and design: J.Y. and Y.Y.; Development of methodology: X.C., Y.Y., and J.Y.; Acquisition of data: X.C., Z.X. and L.C.; Analysis and interpretation of data: X.C. and J.Y.; Writing, review, and/or revision of the manuscript: X.C., and J.Y. with input from all authors; Study supervision: J.Y.

## Acknowledgments

The work was supported by the following grants: the Chinese Academy of Medical Sciences (CAMS) Innovation Fund for Medical Sciences (Grant Nos. 2026-I2M-SXZX14-02, 2023-I2M-3-004, and 2025-12M-XHXX-141 to J.Y.), the National Natural Science Foundation of China (32470721 to Y.Y.,), Tianjin Youth Science and Technology Talent Project (QN20230324 to Y.Y.) and Natural Science Foundation of Tianjin Municipality (24JCYBJC00960 to Y.Y.). We also gratefully acknowledge the technical support of the High-performance Computing Platform of Tianjin Medical University.

## Data Availability

ATAC-seq, DNase-seq, ChIP-seq and genotype data for K562 and GM12878 were obtained from the ENCODE portal (https://www.encodeproject.org), and candidate cis-regulatory element annotations from ENCODE SCREEN (v4)^31^. The hg38 reference genome, phyloP100way conservation scores and RepeatMasker annotations were obtained from the UCSC Genome Browser, and gene annotations from GENCODE (release 38)^46, 47^. TF motifs were obtained from JASPAR2026^32^. K562 MPRA allelic-effect data were obtained from Siraj et al.^38^. Whole-genome sequencing and ATAC-seq data from AML patients are available under controlled access through dbGaP (accession phs000159.v15.p5); access can be requested via the dbGaP authorized-access system. Pretrained model weights were obtained from the official releases of the respective models. All public datasets used in this study are listed with their accession numbers in **Supplementary Table S12**. Evaluation datasets generated in this study will be deposited and made publicly available upon publication. Source data are provided with this paper.

