## Supplementary Figures for "Benchmarking sequence-to-function models across regulatory genomics tasks and biological contexts"

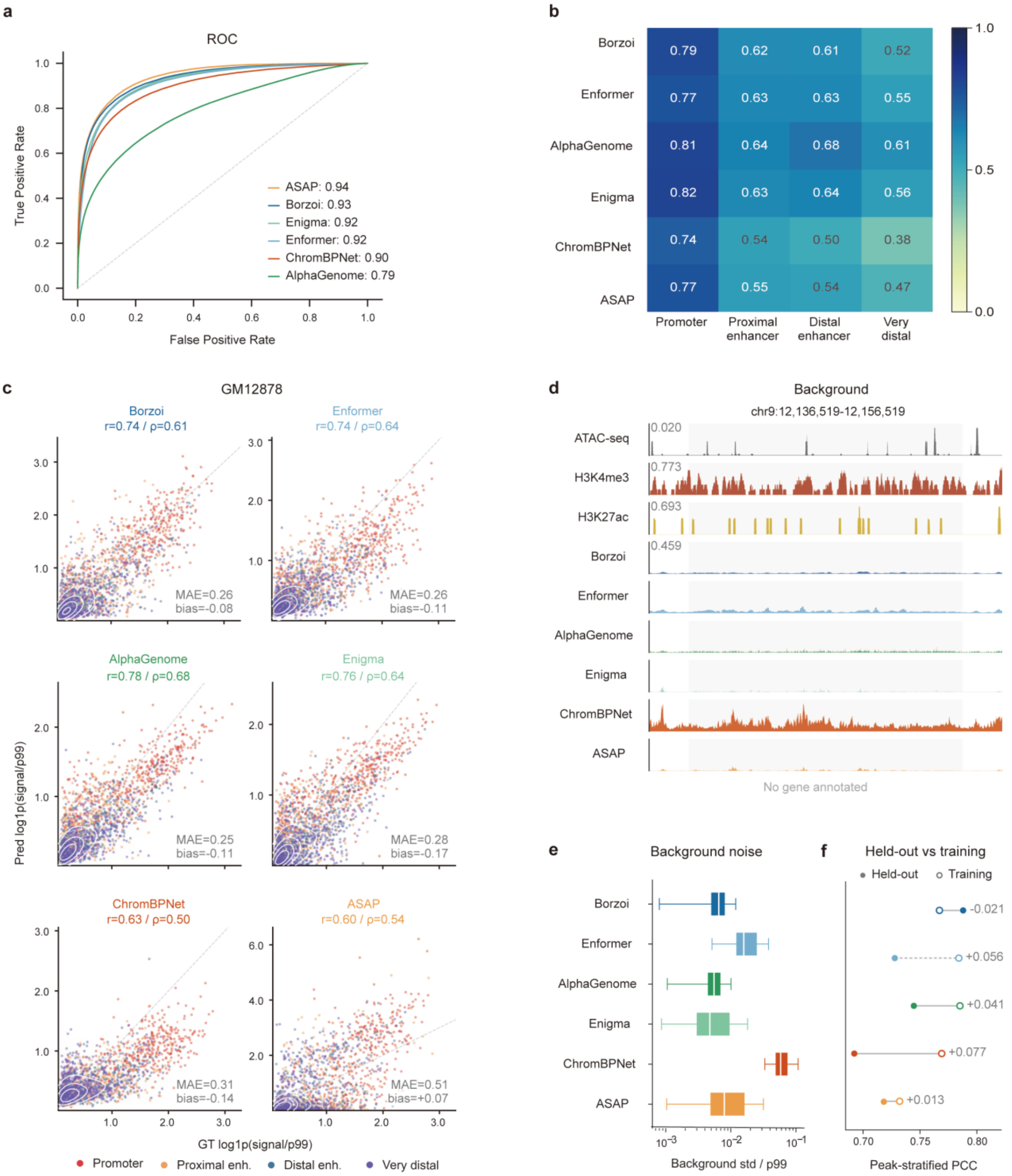


**Supplementary Figure 1. Analyses of chromatin accessibility prediction.**

**(a)** Genome-wide ROC curves in K562 at each model’s native output resolution, without smoothing. **(b)** Spearman ρ between predicted and observed peak signal in GM12878, stratified by distance to the nearest TSS. **(c)** Predicted versus observed signal per GM12878 peak (log1p(signal/p99)). Grey, density of all peaks; points, 500 randomly sampled peaks per distance class; white lines, density contours; dashed line, $y = x$. Statistics by distance class are provided in **Supplementary Table S2**. **(d)** Browser view of a representative peak-free background window in K562. Shading, the sampled 20-kb window. **(e)** Standard deviation of predicted signal in 124 peak-free background windows, normalized to each model’s genome-wide 99th percentile. ChromBPNet versus each other model, Holm-corrected $P \leq 1.4 \times 10^{-17}$ (two-sided paired Wilcoxon signed-rank test). Boxes show the median and interquartile range; whiskers extend to 1.5 × IQR. **(f)** Peak-level Pearson correlation in each model’s held-out (filled) and training (open) regions.

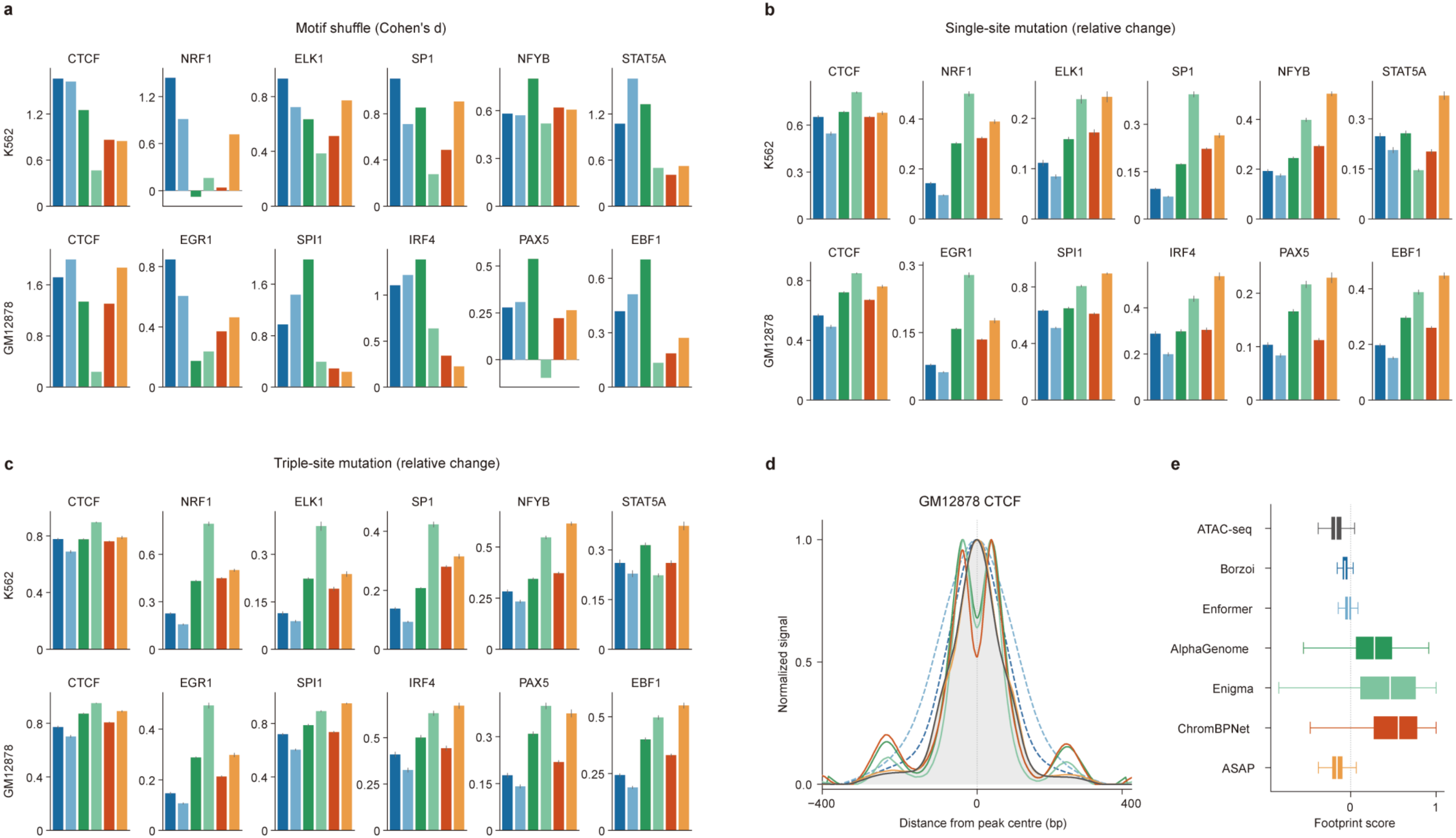

a
Motif shuffle (Cohen's d)
K562
CTCF
0 0.6 1.2
NRF1
0 0.6 1.2
ELK1
0 0.4 0.8
SP1
0 0.4 0.8
NFYB
0 0.3 0.6
STAT5A
0 0.6 1.2
GM12878
CTCF
0 0.8 1.6
EGR1
0 0.4 0.8
SPI1
0 0.8 1.6
IRF4
0 0.5 1
PAX5
0 0.25 0.5
EBF1
0 0.3 0.6
b
Single-site mutation (relative change)
K562
CTCF
0 0.3 0.6
NRF1
0 0.2 0.4
ELK1
0 0.1 0.2
SP1
0 0.15 0.3
NFYB
0 0.2 0.4
STAT5A
0 0.15 0.3
GM12878
CTCF
0 0.4 0.8
EGR1
0 0.15 0.3
SPI1
0 0.4 0.8
IRF4
0 0.2 0.4
PAX5
0 0.1 0.2
EBF1
0 0.2 0.4
c
Triple-site mutation (relative change)
K562
CTCF
0 0.4 0.8
NRF1
0 0.3 0.6
ELK1
0 0.15 0.3
SP1
0 0.2 0.4
NFYB
0 0.25 0.5
STAT5A
0 0.15 0.3
GM12878
CTCF
0 0.4 0.8
EGR1
0 0.2 0.4
SPI1
0 0.4 0.8
IRF4
0 0.25 0.5
PAX5
0 0.15 0.3
EBF1
0 0.25 0.5
d
GM12878 CTCF
Normalized signal
0.0 0.5 1.0
−400 0 400
Distance from peak centre (bp)
e
ATAC-seq
Borzoi
Enformer
AlphaGenome
Enigma
ChromBPNet
ASAP
0 1
Footprint score

**Supplementary Figure 2. Raw motif perturbation effects and CTCF footprints in GM12878.**

**(a)** Cohen’s $d$ for motif shuffling. **(b, c)** Relative change after mutating the most informative position (b) or the three most informative positions (c) of each motif, shown as the 10% trimmed mean ± s.e.m. In (a–c), the top row shows K562 and the bottom row GM12878; each TF has its own y scale. **(d)** Aggregate ATAC-seq and predicted signal around GM12878 CTCF peak centres (n = 33,000 peaks). **(e)** Footprint scores at GM12878 CTCF motifs (n = 36,151–36,269 per track; ChromBPNet, n = 29,661, restricted to regions covered by its peak-only predictions). Boxes show the median and interquartile range; whiskers extend to 1.5 × IQR.

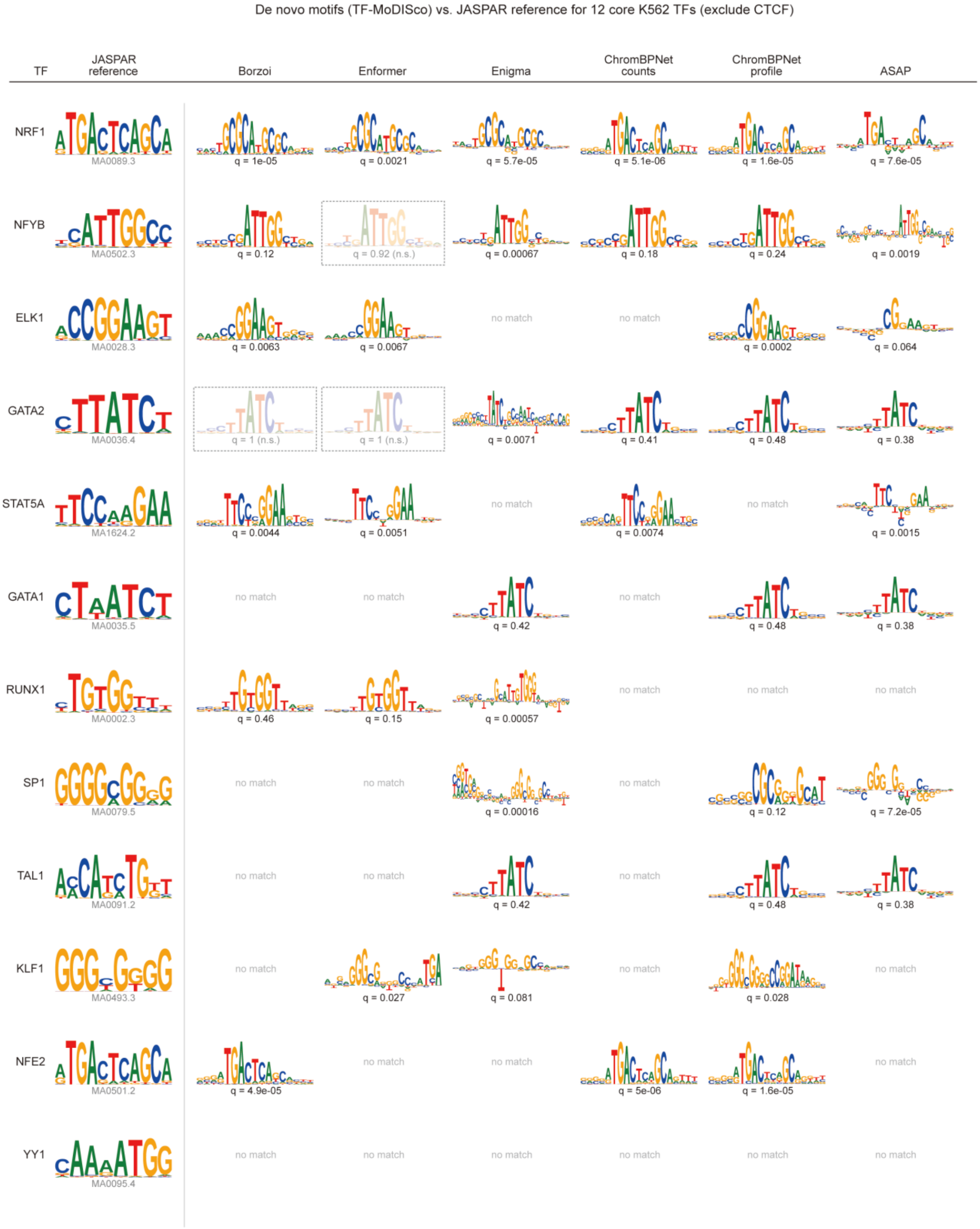


**Supplementary Figure 3. TF-MoDISco motifs compared with JASPAR reference motifs.**

For each of the 12 core K562 TFs (rows), the JASPAR reference motif (left) and the best-matching TF-MoDISco pattern (right) from each model configuration, with its TOMTOM q value. Faded logos in dashed frames, $q \geq 0.5$.

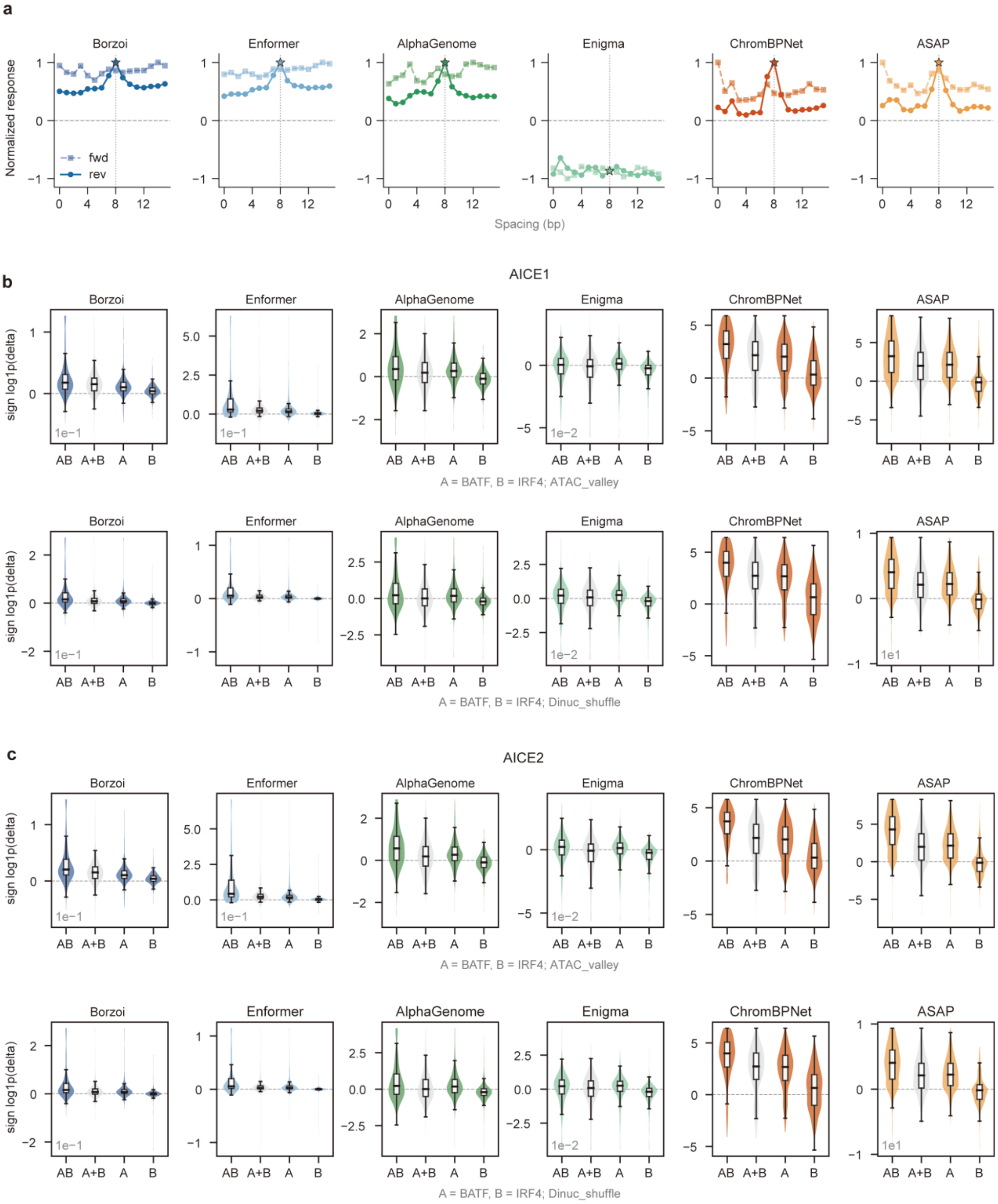


**Supplementary Figure 4. Orientation dependence and superadditivity of composite elements.**

**(a)** Response to GATA1–TAL1 motif pairs by spacing in the rev (TAL1 upstream, solid) and fwd (GATA1 upstream, dashed) orientations. Each curve is normalized to its own maximum; the star marks 8 bp. **(b, c)** Compare predicted signal for joint insertion (AB), the sum of single insertions (A+B), BATF alone (A) and IRF4 alone (B) at AICE1 (**b**, fwd, 4 bp) and AICE2 (**c**, rev, 0 bp) in GM12878, in ATAC valley (top) and dinuc-shuffle (bottom) backgrounds.

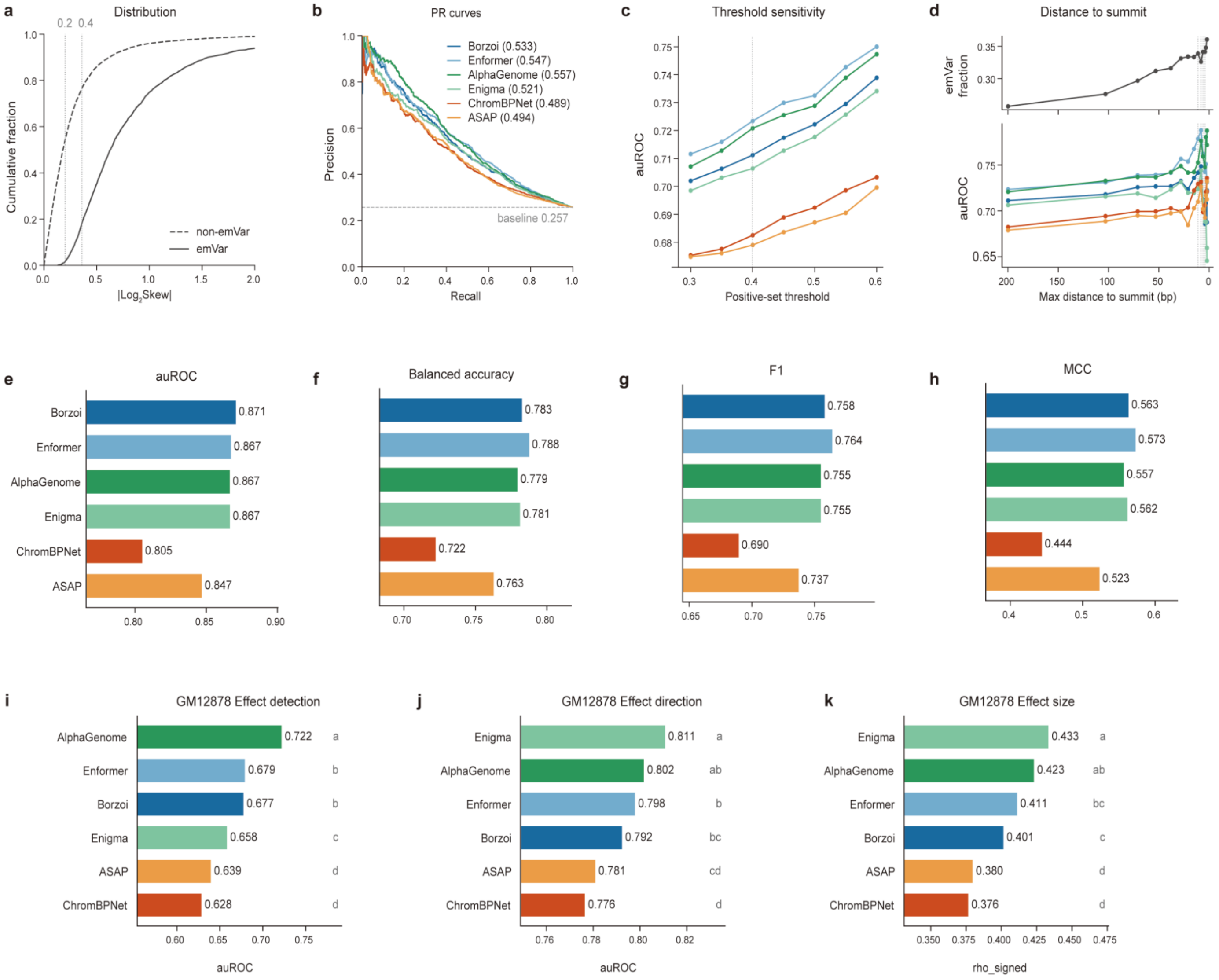

a
Distribution
0.2
0.4
Cumulative fraction
0.0 0.2 0.4 0.6 0.8 1.0
non-emVar
emVar
0.0 0.5 1.0 1.5 2.0
$|Log_2Skew|$
b
PR curves
Precision
0.0 0.2 0.4 0.6 0.8 1.0
Borzoi (0.533)
Enformer (0.547)
AlphaGenome (0.557)
Enigma (0.521)
ChromBPNet (0.489)
ASAP (0.494)
baseline 0.257
0.0 0.2 0.4 0.6 0.8 1.0
Recall
c
Threshold sensitivity
auROC
0.68 0.69 0.70 0.71 0.72 0.73 0.74 0.75
0.3 0.4 0.5 0.6
Positive-set threshold
d
Distance to summit
emVar fraction
0.30 0.35
auROC
0.65 0.70 0.75
200 150 100 50 0
Max distance to summit (bp)
e
auROC
Borzoi 0.871
Enformer 0.867
AlphaGenome 0.867
Enigma 0.867
ChromBPNet 0.805
ASAP 0.847
0.80 0.85 0.90
f
Balanced accuracy
0.783
0.788
0.779
0.781
0.722
0.763
0.70 0.75 0.80
g
F1
0.758
0.764
0.755
0.755
0.690
0.737
0.65 0.70 0.75
h
MCC
0.563
0.573
0.557
0.562
0.444
0.523
0.4 0.5 0.6
i
GM12878 Effect detection
AlphaGenome 0.722 a
Enformer 0.679 b
Borzoi 0.677 b
Enigma 0.658 c
ASAP 0.639 d
ChromBPNet 0.628 d
0.60 0.65 0.70 0.75
auROC
j
GM12878 Effect direction
Enigma 0.811 a
AlphaGenome 0.802 ab
Enformer 0.798 b
Borzoi 0.792 bc
ASAP 0.781 cd
ChromBPNet 0.776 d
0.76 0.78 0.80 0.82
auROC
k
GM12878 Effect size
Enigma 0.433 a
AlphaGenome 0.423 ab
Enformer 0.411 bc
Borzoi 0.401 c
ASAP 0.380 d
ChromBPNet 0.376 d
0.350 0.375 0.400 0.425 0.450 0.475
rho_signed

**Supplementary Figure 5. Additional analyses of variant effect prediction in K562 and GM12878.**

**a-h**, K562. **(a)** Distribution of |Log2Skew| for emVars and non-emVars; dotted lines, negative-set (0.2) and positive-set (0.4) thresholds. **(b)** Precision-recall curves for effect detection, dashed line, positive fraction.**(c)** Effect-detection auROC across positive-set thresholds. **(d)** emVar fraction (top) and effect-detection auROC (bottom) by maximum distance to the peak summit; dotted lines, cutoffs tested by paired bootstrap. **(e-h)** Effect direction measured by auROC, balanced accuracy, F1 and MCC ($n = 1,815$). **(i)** Effect detection, direction and size in GM12878. Models sharing a letter are not significantly different (paired bootstrap).

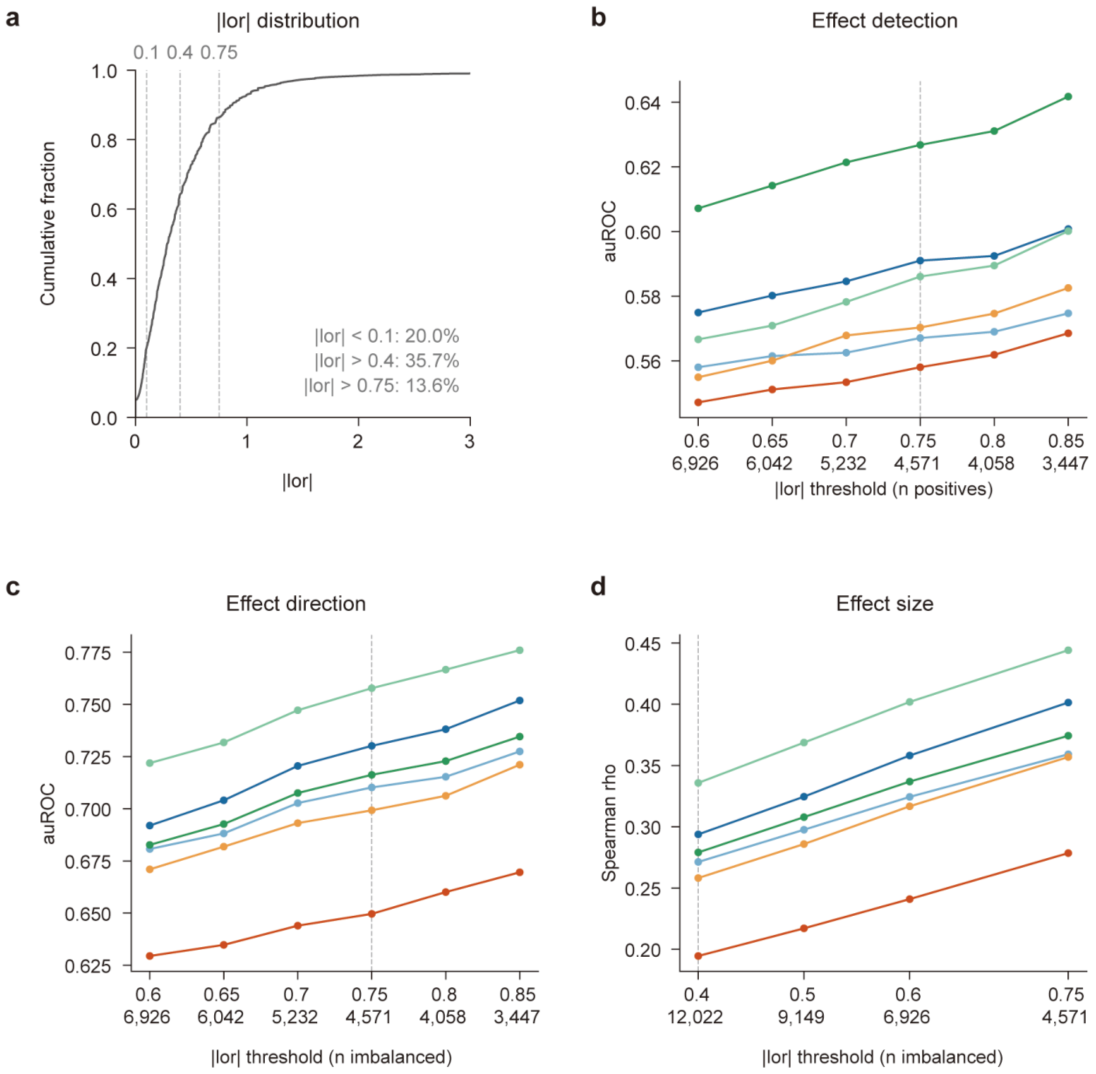


**Supplementary Figure 6. Sensitivity of AML results to the |lor| thresholds.**

**(a)** Distribution of |lor| (n = 33,635 observations from 14 patients); dashed lines, thresholds of 0.1, 0.4 and 0.75. **(b-d)** Effect detection, direction and size across |lor| thresholds. Numbers below each threshold give n, and dashed lines mark the thresholds used in the main analysis.
