## Supplementary Table S1 for "Benchmarking sequence-to-function models across regulatory genomics tasks and biological contexts"

**Supplementary Table S1. Benchmarked models**

| **Model** | **Predicted signal** | **Input window** | **Output window** | **Resolution** | **Tracks** |
| --- | --- | --- | --- | --- | --- |
| *Sequence-only models* | | | | | |
| ChromBPNet | ATAC-seq | 2,114 bp | 1,000 bp | 1 bp | 1 |
| ASAP | ATAC-seq | 2,048 bp | 1,024 bp | 4 bp | 1 |
| Enigma | ATAC-seq / ChIP-seq | 524,288 bp | 196,608 bp | 1 bp | 1,448 |
| Borzoi | DNase-seq / ChIP-seq | 524,288 bp | 196,608 bp | 32 bp | 7,611 |
| Enformer | DNase-seq / ChIP-seq | 393,216 bp | 114,688 bp | 128 bp | 5,313 |
| AlphaGenome | ATAC-seq / ChIP-seq | 1,048,576 bp | 524,288 bp | 1 bp | 5,930 |
| *Multimodal models (DNA sequence plus ATAC-seq)* | | | | | |
| EPCOT | ChIP-seq | 1,600 bp | 1,000 bp | 1,000 bp | 245 |
| SUCCEED (EFP) | ChIP-seq | 1,048,576 bp | 917,504 bp | 1,024 bp | 46 |

Architecture and configuration of the eight benchmarked models. Predicted signal and output window refer to the assay and sequence region used for evaluation in this study; track counts are for human.
