## Supplementary Table S2 for "Benchmarking sequence-to-function models across regulatory genomics tasks and biological contexts"

**Supplementary Table S2.** Chromatin accessibility performance.

**a.** Genome-wide peak discrimination (auPRC; Fig. 1b), pairwise comparisons

| **Model A vs model B** | **Δ auPRC** | ***P*(A > B)** |
| --- | --- | --- |
| *ATAC-seq* | | |
| AlphaGenome vs Enigma | 0.051 | 1.000 |
| AlphaGenome vs ChromBPNet | 0.114 | 1.000 |
| AlphaGenome vs ASAP | 0.033 | 1.000 |
| Enigma vs ChromBPNet | 0.063 | 1.000 |
| Enigma vs ASAP | −0.017 | 0.000 |
| ChromBPNet vs ASAP | −0.080 | 0.000 |
| *DNase-seq* | | |
| Borzoi vs Enformer | 0.069 | 1.000 |

**b.** Agreement between predicted and observed peak signal by peak type in K562 and GM12878

|  | **K562** | | **GM12878** | |
| --- | --- | --- | --- | --- |
| **Model** | *r* | *ρ* | *r* | *ρ* |
| **Promoter** | *n* = 8,366 | | *n* = 13,226 | |
| Borzoi | 0.78 | 0.77 | **0.80** | 0.79 |
| Enformer | 0.74 | 0.73 | 0.77 | 0.77 |
| AlphaGenome | 0.77 | 0.79 | **0.80** | 0.81 |
| Enigma | **0.81** | **0.83** | **0.80** | **0.82** |
| ChromBPNet | 0.66 | 0.65 | 0.73 | 0.74 |
| ASAP | 0.75 | 0.74 | 0.75 | 0.77 |
| **Proximal enhancer** | *n* = 6,564 | | *n* = 13,743 | |
| Borzoi | **0.75** | **0.74** | 0.66 | 0.62 |
| Enformer | 0.74 | **0.74** | 0.67 | 0.63 |
| AlphaGenome | 0.74 | 0.72 | **0.68** | **0.64** |
| Enigma | 0.73 | 0.66 | 0.67 | 0.63 |
| ChromBPNet | 0.69 | 0.68 | 0.57 | 0.54 |
| ASAP | 0.64 | 0.64 | 0.54 | 0.55 |
| **Distal enhancer** | *n* = 25,837 | | *n* = 38,025 | |
| Borzoi | 0.77 | **0.73** | 0.69 | 0.61 |
| Enformer | 0.76 | **0.73** | 0.69 | 0.63 |
| AlphaGenome | **0.79** | **0.73** | **0.75** | **0.68** |
| Enigma | 0.75 | 0.65 | 0.73 | 0.64 |
| ChromBPNet | 0.72 | 0.65 | 0.56 | 0.50 |
| ASAP | 0.66 | 0.63 | 0.55 | 0.54 |
| **Very distal enhancer** | *n* = 57,056 | | *n* = 84,526 | |
| Borzoi | 0.74 | 0.67 | 0.63 | 0.52 |
| Enformer | 0.72 | 0.68 | 0.64 | 0.55 |
| AlphaGenome | **0.78** | **0.70** | **0.71** | **0.61** |
| Enigma | 0.72 | 0.60 | 0.68 | 0.56 |
| ChromBPNet | 0.67 | 0.59 | 0.47 | 0.38 |
| ASAP | 0.60 | 0.58 | 0.48 | 0.47 |
| **All peaks** | *n* = 97,823 | | *n* = 149,520 | |
| Borzoi | 0.82 | 0.74 | 0.74 | 0.61 |
| Enformer | 0.80 | 0.74 | 0.74 | 0.64 |
| AlphaGenome | **0.83** | **0.75** | **0.78** | **0.68** |
| Enigma | 0.81 | 0.68 | 0.76 | 0.64 |
| ChromBPNet | 0.76 | 0.67 | 0.63 | 0.50 |
| ASAP | 0.70 | 0.65 | 0.60 | 0.54 |

a, Δ, auPRC of model A minus model B; models are compared only within the same reference (ATAC-seq or DNase-seq peaks); paired bootstrap over 1-Mb genomic blocks, B = 2,000. All comparisons were significant.

b, Pearson r and Spearman ρ between predicted and observed peak signal (log1p(signal/p99)), computed per peak type on peaks predicted by all six models. n, number of peaks. Bold, highest value in each column within each peak type. Peak-type definitions are given in Methods.
