## Supplementary Table S3 for "Benchmarking sequence-to-function models across regulatory genomics tasks and biological contexts"

**Supplementary Table S3.** Motif shuffle analysis.

**a**

| **TF** | **Borzoi** | **Enformer** | **AlphaGenome** | **Enigma** | **ChromBPNet** | **ASAP** | **Re‑formed (%)** |
| --- | --- | --- | --- | --- | --- | --- | --- |
| *K562* | | | | | | | |
| CTCF | 98 | 98 | 93 | 98 | 100 | 100 | 0.04–0.13 |
| NRF1 | 93 | 94 | 89 | 93 | 100 | 100 | 2.1–2.3 |
| ELK1 | 94 | 95 | 90 | 94 | 100 | 100 | 11.5–12.7 |
| SP1 | 97 | 98 | 94 | 97 | 100 | 100 | 5.4–6.7 |
| NFYB | 97 | 98 | 93 | 97 | 100 | 100 | 13.1–13.3 |
| STAT5A | 99 | 100 | 98 | 99 | 100 | 100 | 43.8–44.4 |
| *GM12878* | | | | | | | |
| CTCF | 94 | 94 | 88 | 94 | 100 | 100 | 0.08–0.11 |
| EGR1 | 100 | 100 | 99 | 100 | 100 | 100 | 2.7 |
| SPI1 | 100 | 100 | 95 | 100 | 100 | 100 | 0.30–0.32 |
| IRF4 | 98 | 99 | 94 | 98 | 100 | 100 | 1.1–1.2 |
| PAX5 | 97 | 99 | 91 | 97 | 100 | 100 | 9.5–10.4 |
| EBF1 | 100 | 100 | 99 | 100 | 100 | 100 | 62.4–63.1 |

**b**

| **TF** | **Borzoi** | **Enformer** | **AlphaGenome** | **Enigma** | **ChromBPNet** | **ASAP** |
| --- | --- | --- | --- | --- | --- | --- |
| *K562* | | | | | | |
| CTCF | 0.32 | 0.24 | −0.06 | −0.22 | −0.05 | 0.08 |
| NRF1 | 0.24 | 0.17 | −0.02 | 0.00 | 0.14 | 0.08 |
| ELK1 | 0.24 | 0.02 | 0.02 | 0.16 | 0.25 | 0.29 |
| SP1 | 0.31 | 0.19 | 0.14 | 0.14 | 0.07 | 0.27 |
| NFYB | 0.32 | 0.30 | 0.39 | −0.13 | 0.28 | 0.32 |
| STAT5A | 0.48 | 0.69 | 0.66 | 0.37 | 0.30 | 0.28 |
| *GM12878* | | | | | | |
| CTCF | 0.23 | 0.27 | −0.11 | −0.14 | −0.15 | 0.05 |
| EGR1 | 0.46 | 0.30 | 0.16 | 0.16 | 0.26 | 0.31 |
| SPI1 | 0.30 | 0.29 | 0.28 | −0.11 | 0.08 | 0.09 |
| IRF4 | 0.45 | 0.48 | 0.55 | 0.12 | 0.11 | −0.06 |
| PAX5 | 0.25 | 0.31 | 0.21 | 0.12 | 0.12 | 0.14 |
| EBF1 | 0.31 | 0.36 | 0.41 | 0.09 | 0.18 | 0.13 |

**c**

| **TF** | **Borzoi** | **Enformer** | **AlphaGenome** | **Enigma** | **ChromBPNet** | **ASAP** |
| --- | --- | --- | --- | --- | --- | --- |
| *K562* | | | | | | |
| CTCF | 8.6×10^−18^ | 1.9×10^−17^ | 4.5×10^−15^ | 1.1×10^−14^ | 3.3×10^−13^ | 7.4×10^−15^ |
| NRF1 | 1.4×10^−16^ | 5.5×10^−13^ | 0.33 | 0.084 | 0.80 | 6.7×10^−16^ |
| ELK1 | 7.0×10^−15^ | 1.5×10^−12^ | 8.2×10^−9^ | 2.3×10^−11^ | 3.9×10^−7^ | 2.3×10^−17^ |
| SP1 | 3.5×10^−16^ | 8.1×10^−12^ | 8.7×10^−12^ | 1.2×10^−10^ | 9.0×10^−6^ | 1.5×10^−17^ |
| NFYB | 1.1×10^−10^ | 2.0×10^−10^ | 6.7×10^−14^ | 8.6×10^−13^ | 2.0×10^−12^ | 7.9×10^−14^ |
| STAT5A | 2.2×10^−17^ | 3.9×10^−18^ | 8.9×10^−18^ | 5.6×10^−14^ | 4.7×10^−17^ | 7.8×10^−18^ |
| *GM12878* | | | | | | |
| CTCF | 7.7×10^−17^ | 3.9×10^−17^ | 2.5×10^−14^ | 3.3×10^−14^ | 7.8×10^−17^ | 7.8×10^−18^ |
| EGR1 | 4.6×10^−14^ | 3.5×10^−11^ | 0.11 | 0.032 | 3.8×10^−4^ | 6.4×10^−7^ |
| SPI1 | 3.9×10^−18^ | 3.9×10^−18^ | 2.6×10^−17^ | 3.9×10^−18^ | 5.0×10^−17^ | 3.9×10^−18^ |
| IRF4 | 2.7×10^−17^ | 1.1×10^−17^ | 4.2×10^−17^ | 8.3×10^−18^ | 2.1×10^−5^ | 5.0×10^−11^ |
| PAX5 | 4.0×10^−5^ | 1.3×10^−6^ | 1.5×10^−6^ | 3.2×10^−5^ | 0.097 | 0.007 |
| EBF1 | 3.3×10^−10^ | 2.3×10^−10^ | 3.2×10^−10^ | 2.0×10^−9^ | 0.13 | 3.9×10^−4^ |

a, Number of motif sites scored by each model (top 100 sites per TF) and percentage of shuffles in which the motif was re-formed, that is, the shuffled sequence still scored ≥ 70% of the original site’s PWM log-odds score (lower values indicate more effective motif disruption; range across models where the scored site sets differ). Each site was shuffled 30 times.

b, Cohen's d of the change in predicted signal when an equal-length flanking control region, rather than the motif, was shuffled.

c, Two-sided Wilcoxon signed-rank P for the change in predicted signal after shuffling the motif (per-site changes tested against zero; not corrected for multiple testing).
