## Supplementary Table S4 for "Benchmarking sequence-to-function models across regulatory genomics tasks and biological contexts"

**Supplementary Table S4.** TOMTOM motif matches.

| **TF** | **Configuration** | **Pattern** | **Seqlets** | **Rank** | **Top match** | **JASPAR ID** | **Matched motif** | **q** |
| --- | --- | --- | --- | --- | --- | --- | --- | --- |
| CTCF | Borzoi | 2 | 6,376 | 1 | CTCF | MA0139.2 | CTCF | 6.4 × 10^−17^ |
|  | Enformer | 1 | 6,922 | 1 | CTCF | MA0139.2 | CTCF | 3.4 × 10^−12^ |
|  | Enigma | 0 | 6,592 | 1 | CTCF | MA0139.2 | CTCF | 2.5 × 10^−14^ |
|  | ChromBPNet (counts) | 0 | 5,741 | 1 | CTCF | MA0139.2 | CTCF | 9.5 × 10^−16^ |
|  | ChromBPNet (profile) | 0 | 8,701 | 1 | CTCF | MA0139.2 | CTCF | 2.6 × 10^−17^ |
|  | ASAP | 0 | 6,675 | 1 | CTCF | MA0139.2 | CTCF | 3.0 × 10^−12^ |
| ELK1 | Borzoi | 4 | 4,548 | 2 | SPIC | MA1954.2 | FOXO1::ELK1 | 0.00634 |
|  | Enformer | 4 | 4,675 | 2 | SPIC | MA1954.2 | FOXO1::ELK1 | 0.00668 |
|  | ChromBPNet (profile) | 6 | 943 | 3 | ETV4 | MA0028.3 | ELK1 | 2.0 × 10^−4^ |
|  | ASAP | 1 | 4,109 | 2 | ELK3 | MA1957.1 | HOXB2::ELK1 | 0.0642 |
| GATA1 | Enigma | 1 | 4,682 | 1 | GATA1::TAL1 | MA0140.3 | GATA1::TAL1 | 0.416 |
|  | ChromBPNet (profile) | 2 | 4,733 | 3 | GATA3 | MA0140.3 | GATA1::TAL1 | 0.479 |
|  | ASAP | 2 | 2,925 | 3 | GATA3 | MA0140.3 | GATA1::TAL1 | 0.378 |
| GATA2 | Enigma | 25 | 548 | 1 | GATA2 | MA0036.4 | GATA2 | 0.0071 |
|  | ChromBPNet (counts) | 1 | 5,340 | 1 | GATA2 | MA0036.4 | GATA2 | 0.413 |
|  | ChromBPNet (profile) | 2 | 4,733 | 2 | GATA3 | MA0036.4 | GATA2 | 0.479 |
|  | ASAP | 2 | 2,925 | 2 | GATA3 | MA0036.4 | GATA2 | 0.378 |
| NFYB | Borzoi | 7 | 1,505 | 3 | NFYC | MA0502.3 | NFYB | 0.117 |
|  | Enigma | 9 | 1,591 | 1 | NFYB | MA0502.3 | NFYB | 6.7 × 10^−4^ |
|  | ChromBPNet (counts) | 5 | 675 | 3 | NFYC | MA0502.3 | NFYB | 0.178 |
|  | ChromBPNet (profile) | 4 | 2,133 | 3 | NFYC | MA0502.3 | NFYB | 0.243 |
|  | ASAP | 62 | 73 | 1 | NFYB | MA0502.3 | NFYB | 0.00191 |
| NRF1 | Borzoi | 6 | 1,565 | 1 | NRF1 | MA0506.3 | NRF1 | 1.0 × 10^−5^ |
|  | Enformer | 11 | 1,211 | 1 | NRF1 | MA0506.3 | NRF1 | 0.00211 |
|  | Enigma | 17 | 749 | 1 | NRF1 | MA0506.3 | NRF1 | 5.7 × 10^−5^ |
|  | ChromBPNet (counts) | 10 | 298 | 1 | MAFG::NRF1 | MA0089.3 | MAFG::NRF1 | 5.1 × 10^−6^ |
|  | ChromBPNet (profile) | 12 | 357 | 3 | NFE2L2 | MA0089.3 | MAFG::NRF1 | 1.6 × 10^−5^ |
|  | ASAP | 9 | 1,266 | 2 | MAFK | MA0089.3 | MAFG::NRF1 | 7.6 × 10^−5^ |
| RUNX1 | Borzoi | 14 | 841 | 2 | BCL11B^a^ | MA0002.3 | RUNX1 | 0.458 |
|  | Enformer | 10 | 1,365 | 1 | RUNX1 | MA0002.3 | RUNX1 | 0.149 |
|  | Enigma | 57 | 64 | 1 | RUNX1 | MA0002.3 | RUNX1 | 5.7 × 10^−4^ |
| SP1 | Enigma | 38 | 194 | 3 | KLF12 | MA0079.5 | SP1 | 1.6 × 10^−4^ |
|  | ChromBPNet (profile) | 22 | 51 | 3 | KLF8 | MA0079.5 | SP1 | 0.121 |
|  | ASAP | 20 | 605 | 2 | SP4 | MA0079.5 | SP1 | 7.2 × 10^−5^ |
| STAT5A | Borzoi | 17 | 608 | 1 | STAT5A::STAT5B | MA0519.2 | STAT5A::STAT5B | 0.00443 |
|  | Enformer | 19 | 707 | 1 | STAT5A | MA1624.2 | STAT5A | 0.00506 |
|  | ChromBPNet (counts) | 13 | 222 | 1 | STAT5A::STAT5B | MA0519.2 | STAT5A::STAT5B | 0.00738 |
|  | ASAP | 29 | 416 | 2 | STAT4 | MA1624.2 | STAT5A | 0.00154 |
| YY1 | Not recovered by any configuration | | | | | | | |
| TAL1 | Enigma | 1 | 4,682 | 1 | GATA1::TAL1 | MA0140.3 | GATA1::TAL1 | 0.416 |
|  | ChromBPNet (profile) | 2 | 4,733 | 3 | GATA3^a^ | MA0140.3 | GATA1::TAL1 | 0.479 |
|  | ASAP | 2 | 2,925 | 3 | GATA3^a^ | MA0140.3 | GATA1::TAL1 | 0.378 |
| KLF1 | Enformer | 47 | 28 | 3 | KLF7 | MA0493.3 | KLF1 | 0.0274 |
|  | Enigma | 28 | 508 | 3 | KLF4 | MA0493.3 | KLF1 | 0.0807 |
|  | ChromBPNet (profile) | 27 | 28 | 3 | KLF4 | MA0493.3 | KLF1 | 0.0279 |
| NFE2 | Borzoi | 1 | 7,147 | 2 | NFE2L2 | MA0501.2 | MAF::NFE2 | 4.9 × 10^−5^ |
|  | ChromBPNet (counts) | 10 | 298 | 3 | MAFG::NRF1 | MA0501.2 | MAF::NFE2 | 5.0 × 10^−6^ |
|  | ChromBPNet (profile) | 12 | 357 | 2 | NFE2L2 | MA0501.2 | MAF::NFE2 | 1.6 × 10^−5^ |

For each core TF and configuration, the significant match (q < 0.5) with the lowest q is shown. Patterns are numbered within each configuration. Rank, position of the core-TF motif among all JASPAR matches of the pattern (1 = most similar); Top match, the most similar JASPAR motif. Patterns matching MAFG::NRF1 (MA0089.3) were assigned to NRF1. AlphaGenome was not included.

^a^ Top match from a different TF family.
