## Supplementary Table S5 for "Benchmarking sequence-to-function models across regulatory genomics tasks and biological contexts"

**Supplementary Table S5.** Spamo motif spacing.

**a.** BATF–IRF4 (GM12878)

| **Spacing (bp)** | **BATF→IRF4** | | | **IRF4→BATF** | | |
| --- | --- | --- | --- | --- | --- | --- |
|  | **Pairs** | **Fold** | **P** | **Pairs** | **Fold** | **P** |
| **0** | 288 | 1.1 | – | **726** | **4.2** | **2.7 × 10^−109^**  (AICE2) |
| 1 | 164 | 0.8 | – | 252 | 1.2 | – |
| 2 | 196 | 0.9 | – | 218 | 1.0 | – |
| 3 | 222 | 1.0 | – | 291 | 1.4 | – |
| **4** | **695** | **3.3** | **1.6 × 10^−96^**  (AICE1) | 258 | 1.2 | – |
| 5 | 272 | 1.3 | – | 253 | 1.2 | – |
| **6** | **457** | **2.2** | **8.2 × 10^−22^** | 257 | 1.2 | – |
| 7 | 230 | 1.1 | – | 265 | 1.3 | – |
| 8 | 264 | 1.2 | – | 324 | 1.5 | – |
| 9 | 248 | 1.2 | – | 312 | 1.5 | – |
| 10 | 314 | 1.5 | – | 268 | 1.3 | – |
| 11 | 280 | 1.3 | – | 250 | 1.2 | – |
| 12 | 261 | 1.2 | – | 266 | 1.3 | – |

**b.** GATA1–TAL1 (K562)

| **Spacing (bp)** | **TAL1→GATA1** | | | **GATA1→TAL1** | | |
| --- | --- | --- | --- | --- | --- | --- |
|  | **Pairs** | **Fold** | **P** | **Pairs** | **Fold** | **P** |
| 0 | 8 | 1.8 | – | 20 | 4.2 | – |
| 1 | 10 | 2.1 | – | 15 | 3.3 | – |
| 2 | 12 | 2.5 | – | 8 | 1.7 | – |
| 3 | 7 | 1.5 | – | 21 | 4.5 | – |
| 4 | 13 | 3.1 | – | 14 | 3.3 | – |
| 5 | 12 | 2.8 | – | 11 | 2.4 | – |
| 6 | 6 | 1.4 | – | 6 | 1.3 | – |
| **7** | **37** | **8.0** | **1.4 × 10^−7^** | 9 | 2.1 | – |
| **8** | **71** | **15.6** | **1.1 × 10^−28^** | 6 | 1.4 | – |
| **9** | **33** | **7.3** | **7.2 × 10^−6^** | 8 | 1.9 | – |
| 10 | 6 | 1.4 | – | 12 | 2.6 | – |
| 11 | 12 | 2.6 | – | 10 | 2.1 | – |
| 12 | 12 | 2.8 | – | 9 | 2.1 | – |
| 13 | 16 | 3.7 | – | 13 | 3.0 | – |
| 14 | 17 | 3.7 | – | 10 | 2.3 | – |
| 15 | 13 | 3.1 | – | 12 | 2.5 | – |

Arrows give the 5′–3′ order of the two motifs on the strand of the IRF4 half-site (a) or of the GATA site (b); the strands of the palindromic BATF motif (a) and of the TAL1 E-box (b) are pooled. Pairs, motif pairs in BATF or IRF4 peaks (a) and in peaks bound by both GATA1 and TAL1 (b); Fold, Pairs relative to the mean over 100 dinucleotide-shuffled copies of the same sequences; P, SpaMo P corrected for the spacings and orientations tested (–, not significant). Significant spacings in bold.
