## Supplementary Table S6 for "Benchmarking sequence-to-function models across regulatory genomics tasks and biological contexts"

**Supplementary Table S6.** Superadditivity tests.

| **Model** | ***n*** | **Median AB** | **Median A+B** | **AB > A+B (%)** | ***P* (Holm)** | ***r*** |
| --- | --- | --- | --- | --- | --- | --- |
| **BATF–IRF4 AICE1 (4 bp, forward)** | | | | | | |
| *ATAC valley background* | | | | | | |
| Borzoi | 500 | 0.0178 | 0.0154 | 51.4 | 5.0 × 10^−4^ | 0.19 |
| Enformer | 500 | 0.0289 | 0.0217 | 62.0 | 1.3 × 10^−15^ | 0.43 |
| AlphaGenome | 500 | 0.420 | 0.202 | 58.4 | 4.8 × 10^−8^ | 0.30 |
| Enigma^a^ | 500 | 0.000421 | −0.000810 | 59.6 | 1.2 × 10^−7^ | 0.29 |
| ChromBPNet | 500 | 24.0 | 7.69 | 70.8 | 1.3 × 10^−26^ | **0.57** |
| ASAP | 500 | 24.5 | 6.37 | **71.0** | 2.1 × 10^−25^ | 0.55 |
| *Dinucleotide-shuffled background* | | | | | | |
| Borzoi | 500 | 0.0159 | 0.00766 | 68.0 | 3.4 × 10^−22^ | 0.51 |
| Enformer | 500 | 0.0563 | 0.0224 | 74.2 | 5.5 × 10^−31^ | 0.61 |
| AlphaGenome | 500 | 0.254 | 0.00391 | 59.6 | 8.9 × 10^−9^ | 0.32 |
| Enigma^a^ | 500 | 0.00214 | 0.000792 | 60.6 | 1.8 × 10^−7^ | 0.29 |
| ChromBPNet | 500 | 53.0 | 14.3 | 74.6 | 1.0 × 10^−34^ | **0.65** |
| ASAP | 500 | 55.2 | 7.29 | **76.0** | 1.2 × 10^−32^ | 0.63 |
| **BATF–IRF4 AICE2 (0 bp, reverse)** | | | | | | |
| *ATAC valley background* | | | | | | |
| Borzoi | 500 | 0.0206 | 0.0154 | 62.4 | 5.2 × 10^−15^ | 0.42 |
| Enformer | 500 | 0.0437 | 0.0217 | 73.6 | 1.9 × 10^−41^ | 0.71 |
| AlphaGenome | 500 | 0.765 | 0.202 | 68.6 | 1.5 × 10^−23^ | 0.53 |
| Enigma^a^ | 500 | 0.00222 | −0.000810 | 74.2 | 9.7 × 10^−32^ | 0.62 |
| ChromBPNet | 500 | 40.0 | 7.69 | 85.0 | 2.1 × 10^−55^ | 0.82 |
| ASAP | 500 | 71.8 | 6.37 | **89.0** | 7.4 × 10^−60^ | **0.85** |
| *Dinucleotide-shuffled background* | | | | | | |
| Borzoi | 500 | 0.0223 | 0.00766 | 77.2 | 3.8 × 10^−40^ | 0.70 |
| Enformer | 500 | 0.0834 | 0.0224 | 84.6 | 1.1 × 10^−54^ | **0.82** |
| AlphaGenome | 500 | 0.613 | 0.00391 | 68.8 | 1.8 × 10^−23^ | 0.53 |
| Enigma^a^ | 500 | 0.00401 | 0.000792 | 72.0 | 1.6 × 10^−26^ | 0.56 |
| ChromBPNet | 500 | 64.0 | 14.3 | 83.4 | 9.5 × 10^−49^ | 0.77 |
| ASAP | 500 | 95.1 | 7.29 | **86.6** | 7.7 × 10^−52^ | 0.79 |
| **GATA1–TAL1 (8 bp, reverse)** | | | | | | |
| *ATAC valley background* | | | | | | |
| Borzoi | 500 | 0.00536 | 0.00296 | 56.4 | 5.3 × 10^−5^ | 0.22 |
| Enformer | 500 | 0.00281 | 0.00138 | 61.4 | 3.6 × 10^−9^ | 0.32 |
| AlphaGenome | 500 | 0.369 | 0.221 | 62.4 | 5.0 × 10^−11^ | 0.36 |
| Enigma | 500 | −0.00565 | −0.00475 | 54.0 | 0.063 | 0.10 |
| ChromBPNet | 500 | 10.8 | 1.30 | **75.2** | 1.4 × 10^−33^ | **0.64** |
| ASAP | 500 | 232 | 30.1 | 74.6 | 8.4 × 10^−34^ | **0.64** |
| *Dinucleotide-shuffled background* | | | | | | |
| Borzoi | 500 | 0.00136 | −0.000236 | 60.4 | 3.6 × 10^−9^ | 0.32 |
| Enformer | 500 | 0.00179 | 0.000438 | 62.8 | 3.7 × 10^−17^ | 0.45 |
| AlphaGenome | 500 | 0.141 | 0.0390 | 58.0 | 4.8 × 10^−6^ | 0.25 |
| Enigma | 500 | −0.00510 | −0.00498 | 54.8 | 0.060 | 0.11 |
| ChromBPNet | 500 | 19.1 | 3.28 | **72.6** | 2.3 × 10^−29^ | **0.59** |
| ASAP | 500 | 221 | 14.2 | 72.0 | 5.7 × 10^−28^ | 0.58 |

n, number of sequences; AB, both motifs inserted; A+B, sum of the two single-motif effects; r, matched-pairs rank-biserial correlation. P values are Holm-corrected across all 36 tests. Bold, highest r within each configuration and background. Median AB and A+B are on each model's native prediction scale and are not comparable across models.

^a^ Superadditivity is significant, but the spacing curve shows no peak at the target spacing.
