## Supplementary Table S7 for "Benchmarking sequence-to-function models across regulatory genomics tasks and biological contexts"

**Supplementary Table S7.** Variant effect pairwise comparisons.

**a.** K562 variant effect (variants resampled)

|  | **Detection, auROC** | | **Detection, auPRC** | | **Direction, auROC** | | **Effect size, ρ_signed_** | |
| --- | --- | --- | --- | --- | --- | --- | --- | --- |
| **Model A vs model B** | **Δ** | ***P*(A > B)** | **Δ** | ***P*(A > B)** | **Δ** | ***P*(A > B)** | **Δ** | ***P*(A > B)** |
| Borzoi vs Enformer | **−0.012** | **0.018** | **−0.014** | **0.018** | 0.003 | 0.696 | 0.001 | 0.532 |
| Borzoi vs AlphaGenome | −0.010 | 0.080 | **−0.024** | **0.002** | 0.004 | 0.742 | −0.001 | 0.475 |
| Borzoi vs Enigma | 0.005 | 0.773 | 0.012 | 0.944 | 0.004 | 0.731 | 0.005 | 0.660 |
| Borzoi vs ChromBPNet | **0.029** | **1.000** | **0.044** | **1.000** | **0.066** | **1.000** | **0.097** | **1.000** |
| Borzoi vs ASAP | **0.032** | **1.000** | **0.039** | **1.000** | **0.024** | **1.000** | **0.036** | **0.999** |
| Enformer vs AlphaGenome | 0.003 | 0.679 | −0.010 | 0.102 | 0.001 | 0.561 | −0.002 | 0.470 |
| Enformer vs Enigma | **0.017** | **0.994** | **0.026** | **0.999** | 0.001 | 0.538 | 0.004 | 0.643 |
| Enformer vs ChromBPNet | **0.041** | **1.000** | **0.058** | **1.000** | **0.062** | **1.000** | **0.096** | **1.000** |
| Enformer vs ASAP | **0.044** | **1.000** | **0.053** | **1.000** | **0.020** | **0.996** | **0.035** | **0.999** |
| AlphaGenome vs Enigma | **0.014** | **0.987** | **0.036** | **1.000** | 0.000 | 0.482 | 0.006 | 0.691 |
| AlphaGenome vs ChromBPNet | **0.038** | **1.000** | **0.068** | **1.000** | **0.061** | **1.000** | **0.098** | **1.000** |
| AlphaGenome vs ASAP | **0.042** | **1.000** | **0.063** | **1.000** | **0.020** | **0.991** | **0.037** | **0.999** |
| Enigma vs ChromBPNet | **0.024** | **0.999** | **0.032** | **1.000** | **0.061** | **1.000** | **0.092** | **1.000** |
| Enigma vs ASAP | **0.027** | **1.000** | **0.027** | **1.000** | **0.020** | **0.996** | **0.031** | **0.996** |
| ChromBPNet vs ASAP | 0.003 | 0.663 | −0.005 | 0.331 | **−0.042** | **0.000** | **−0.061** | **0.000** |

**b.** GM12878 variant effect (variants resampled)

|  | **Detection, auROC** | | **Detection, auPRC** | | **Direction, auROC** | | **Effect size, ρ_signed_** | |
| --- | --- | --- | --- | --- | --- | --- | --- | --- |
| **Model A vs model B** | **Δ** | ***P*(A > B)** | **Δ** | ***P*(A > B)** | **Δ** | ***P*(A > B)** | **Δ** | ***P*(A > B)** |
| Borzoi vs Enformer | −0.002 | 0.405 | **−0.013** | **0.015** | −0.005 | 0.210 | −0.010 | 0.141 |
| Borzoi vs AlphaGenome | **−0.044** | **0.000** | **−0.057** | **0.000** | −0.009 | 0.120 | **−0.022** | **0.016** |
| Borzoi vs Enigma | **0.019** | **0.996** | **0.012** | **0.960** | **−0.018** | **0.004** | **−0.032** | **0.000** |
| Borzoi vs ChromBPNet | **0.049** | **1.000** | **0.048** | **1.000** | **0.016** | **0.967** | **0.025** | **0.989** |
| Borzoi vs ASAP | **0.038** | **1.000** | **0.033** | **1.000** | 0.011 | 0.893 | **0.022** | **0.979** |
| Enformer vs AlphaGenome | **−0.043** | **0.000** | **−0.043** | **0.000** | −0.004 | 0.325 | −0.012 | 0.116 |
| Enformer vs Enigma | **0.021** | **1.000** | **0.025** | **1.000** | **−0.013** | **0.026** | **−0.022** | **0.003** |
| Enformer vs ChromBPNet | **0.051** | **1.000** | **0.062** | **1.000** | **0.021** | **0.994** | **0.035** | **0.998** |
| Enformer vs ASAP | **0.040** | **1.000** | **0.046** | **1.000** | **0.017** | **0.969** | **0.031** | **1.000** |
| AlphaGenome vs Enigma | **0.064** | **1.000** | **0.069** | **1.000** | −0.009 | 0.095 | −0.010 | 0.122 |
| AlphaGenome vs ChromBPNet | **0.093** | **1.000** | **0.105** | **1.000** | **0.025** | **0.999** | **0.047** | **1.000** |
| AlphaGenome vs ASAP | **0.082** | **1.000** | **0.089** | **1.000** | **0.021** | **0.990** | **0.043** | **1.000** |
| Enigma vs ChromBPNet | **0.030** | **1.000** | **0.036** | **1.000** | **0.034** | **1.000** | **0.057** | **1.000** |
| Enigma vs ASAP | **0.019** | **0.997** | **0.021** | **1.000** | **0.030** | **1.000** | **0.054** | **1.000** |
| ChromBPNet vs ASAP | −0.011 | 0.072 | **−0.016** | **0.015** | −0.004 | 0.303 | −0.003 | 0.383 |

**c.** AML variant effect (patients resampled)

|  | **Detection, auROC** | | **Detection, auPRC** | | **Direction, auROC** | | **Effect size, ρ_signed_** | |
| --- | --- | --- | --- | --- | --- | --- | --- | --- |
| **Model A vs model B** | **Δ** | ***P*(A > B)** | **Δ** | ***P*(A > B)** | **Δ** | ***P*(A > B)** | **Δ** | ***P*(A > B)** |
| Borzoi vs Enformer | **0.024** | **1.000** | **0.021** | **1.000** | **0.020** | **0.998** | **0.023** | **0.997** |
| Borzoi vs AlphaGenome | **−0.036** | **0.000** | **−0.024** | **0.000** | **0.014** | **0.994** | **0.015** | **0.964** |
| Borzoi vs Enigma | 0.005 | 0.819 | **0.014** | **0.990** | **−0.028** | **0.001** | **−0.042** | **0.001** |
| Borzoi vs ChromBPNet | **0.033** | **1.000** | **0.045** | **1.000** | **0.080** | **1.000** | **0.099** | **1.000** |
| Borzoi vs ASAP | **0.021** | **0.993** | **0.028** | **0.998** | **0.031** | **1.000** | **0.036** | **1.000** |
| Enformer vs AlphaGenome | **−0.060** | **0.000** | **−0.044** | **0.000** | −0.006 | 0.130 | −0.008 | 0.159 |
| Enformer vs Enigma | **−0.019** | **0.013** | −0.006 | 0.186 | **−0.048** | **0.000** | **−0.065** | **0.000** |
| Enformer vs ChromBPNet | 0.009 | 0.789 | **0.024** | **0.986** | **0.061** | **1.000** | **0.077** | **1.000** |
| Enformer vs ASAP | −0.003 | 0.386 | 0.008 | 0.802 | **0.011** | **0.995** | **0.013** | **0.989** |
| AlphaGenome vs Enigma | **0.041** | **1.000** | **0.038** | **1.000** | **−0.041** | **0.000** | **−0.057** | **0.000** |
| AlphaGenome vs ChromBPNet | **0.069** | **1.000** | **0.068** | **1.000** | **0.067** | **1.000** | **0.085** | **1.000** |
| AlphaGenome vs ASAP | **0.056** | **1.000** | **0.052** | **1.000** | **0.017** | **0.996** | **0.021** | **0.980** |
| Enigma vs ChromBPNet | **0.028** | **0.996** | **0.030** | **0.998** | **0.108** | **1.000** | **0.141** | **1.000** |
| Enigma vs ASAP | **0.016** | **0.968** | 0.014 | 0.925 | **0.058** | **1.000** | **0.078** | **1.000** |
| ChromBPNet vs ASAP | −0.012 | 0.089 | **−0.016** | **0.025** | **−0.050** | **0.000** | **−0.064** | **0.000** |

Δ, metric of model A minus model B. Effect size, signed Spearman correlation in the emVar (K562) or allelic-imbalance (GM12878, AML) group. Bold, P(A > B) < 0.05 or > 0.95. B = 2,000.
