## Supplementary Table S8 for "Benchmarking sequence-to-function models across regulatory genomics tasks and biological contexts"

**Supplementary Table S8.** AML patient quality control.

|  |  |  |  | **Both-allele fraction (sites)** | |  |  |
| --- | --- | --- | --- | --- | --- | --- | --- |
| **Patient** | **WGS coverage (×)** | **FREEMIX** | **ATAC-seq reads (M)** | **Before filter** | **After filter** | **Removed by WGS AF filter (%)** | **Observations** |
| **Analysed (n = 14)** | | | | | | | |
| 186481 | 70.8 | 0.0002 | 14.8 | 0.878 (123) | 0.927 (96) | 2.8 | 203 |
| 242129 | 137.7 | 0.0004 | 65.4 | 0.548 (714) | 0.907 (280) | 7.6 | 455 |
| 275786 | 55.8 | 0.0006 | 136.2 | 0.513 (10,418) | 0.844 (5,397) | 12.5 | 2,447 |
| 296361 | 84.5 | 0.0010 | 56.3 | 0.972 (2,804) | 0.991 (2,587) | 1.1 | 2,536 |
| 348685 | 61.9 | 0.0003 | 49.6 | 0.943 (785) | 0.968 (688) | 1.0 | 904 |
| 375182 | 88.3 | 0.0001 | 111.2 | 0.845 (607) | 0.935 (185) | 1.1 | 270 |
| 407992 | 33.2 | 0.0003 | 155.0 | 0.414 (10,370) | 0.771 (4,739) | 14.8 | 2,129 |
| 412761 | 70.0 | 0.0007 | 83.7 | 0.941 (588) | 0.989 (377) | 3.5 | 574 |
| 463352 | 90.1 | 0.0006 | 83.3 | 0.542 (1,200) | 0.896 (518) | 10.3 | 594 |
| 570755 | 28.9 | 0.0011 | 188.9 | 0.923 (1,658) | 0.981 (725) | 3.9 | 895 |
| 595704 | 92.5 | 0.0008 | 236.3 | 0.954 (5,227) | 0.991 (3,249) | 1.7 | 2,293 |
| 619751 | 81.1 | 0.0001 | 123.6 | 0.813 (477) | 0.924 (144) | 1.4 | 262 |
| 673778 | 70.3 | 0.0006 | 109.9 | 0.459 (5,245) | 0.787 (2,256) | 13.6 | 2,285 |
| 868442 | 66.0 | 0.0029 | 54.2 | 0.964 (2,871) | 0.993 (2,498) | 1.4 | 2,886 |
| *Pooled* | *–* | *–* | *–* | *0.636 (43,087)* | *0.889 (23,739)* | *6.9* | *18,733* |
| **Excluded: WGS/ATAC-seq genotype discordance (n = 3)** | | | | | | | |
| 179016 | 76.0 | 0.0283 | 119.4 | 0.409 (3,833) | 0.518 (689) | – | – |
| 202127 | 58.3 | 0.0371 | 131.9 | 0.461 (4,435) | 0.638 (1,278) | – | – |
| 263578 | 79.5 | 0.0048 | 31.4 | 0.531 (49) | 0.500 (4) | – | – |

WGS coverage, mean depth of the duplicate-marked WGS BAM. FREEMIX, VerifyBamID2 contamination estimate for the WGS BAM, reported for quality control and not used for exclusion. ATAC-seq reads, after duplicate removal. Both-allele fraction, fraction of WGS heterozygous SNVs with ≥ 30 ATAC-seq reads at which each allele had ≥ 2 reads, before and after the WGS allele-fraction filter; number of sites in parentheses. Removed by WGS AF filter, percentage of analysis-region sites removed by the filter. Observations, patient–variant observations in the analysis set. Pooled, over the 14 analysed patients (site-weighted).

Five further patients were excluded before genotyping for low WGS coverage (estimated mean coverage before duplicate marking, not directly comparable with the WGS coverage column): 816067 (3.2×), 418499 (11.4×), 345701 (15.6×), 507202 (18.1×), 427366 (29.1×).
