## Supplementary Table S9 for "Benchmarking sequence-to-function models across regulatory genomics tasks and biological contexts"

**Supplementary Table S9.** Shared failure logistic regression.

| **Variable** | **OR [95% CI]** | ***P*** |
| --- | --- | --- |
| **Base model (*n* = 2,587; McFadden R^2^ = 0.190)** | | |
| Motif density | 2.63 [2.35–2.94] | 2.3 × 10^−63^ |
| Repeat coverage | 0.74 [0.66–0.83] | 6.5 × 10^−8^ |
| GC content | 1.26 [1.13–1.40] | 2.2 × 10^−5^ |
| phyloP (mean) | 0.94 [0.86–1.04] | 0.23 |
| **phyloP as 90th percentile (*n* = 2,587; McFadden R^2^ = 0.189)** | | |
| Motif density | 2.64 [2.36–2.95] | 1.1 × 10^−63^ |
| Repeat coverage | 0.75 [0.67–0.84] | 6.4 × 10^−7^ |
| GC content | 1.26 [1.13–1.40] | 2.2 × 10^−5^ |
| phyloP (90th percentile) | 1.02 [0.93–1.12] | 0.69 |
| **phyloP as high-conservation fraction (*n* = 2,587; McFadden R^2^ = 0.189)** | | |
| Motif density | 2.64 [2.36–2.95] | 1.3 × 10^−63^ |
| Repeat coverage | 0.75 [0.67–0.83] | 2.8 × 10^−7^ |
| GC content | 1.26 [1.13–1.40] | 1.9 × 10^−5^ |
| phyloP (high-conservation fraction) | 0.99 [0.90–1.09] | 0.85 |
| **Base model + peak width (*n* = 2,587; McFadden R^2^ = 0.190)** | | |
| Motif density | 2.57 [2.06–3.21] | 4.9 × 10^−17^ |
| Repeat coverage | 0.74 [0.66–0.83] | 6.5 × 10^−8^ |
| GC content | 1.26 [1.13–1.41] | 3.2 × 10^−5^ |
| phyloP (mean) | 0.94 [0.86–1.04] | 0.23 |
| Peak width | 1.02 [0.84–1.25] | 0.82 |
| **Variance inflation factor (base model)** | | |
|  | *Extreme groups* | *All peaks* |
| Motif density | 1.28 | 1.32 |
| Repeat coverage | 1.18 | 1.14 |
| GC content | 1.42 | 1.44 |
| phyloP (mean) | 1.03 | 1.04 |

Outcome: universal success (n = 902) versus universal failure (n = 1,685). ORs are per standard deviation of each variable; OR > 1 indicates higher odds of universal success. Variance inflation factors were computed on the two extreme groups (n = 2,587) and, as a check, on all analysed peaks (n = 77,048).
