## Supplementary Table S10 for "Benchmarking sequence-to-function models across regulatory genomics tasks and biological contexts"

**Supplementary Table S10.** Model capability comparison.

**a.** Values underlying the capability radar (Fig. 6f)

| **Axis / sub-task** | **Borzoi** | **Enformer** | **AlphaGenome** | **Enigma** | **ChromBPNet** | **ASAP** |
| --- | --- | --- | --- | --- | --- | --- |
| **Peak strength** (Spearman ρ of total peak signal across common peaks) | | | | | | |
| All common peaks | 0.739 | 0.745 | **0.752** | 0.679 | 0.673 | 0.650 |
| *Axis score* | *0.88* | *0.93* | ***1.00*** | *0.29* | *0.23* | *0.00* |
| **Histone signal** (auPRC (GM12878)) | | | | | | |
| H3K27ac | 0.751 | **0.846** | 0.799 | 0.736 | – | – |
| H3K4me3 | 0.878 | **0.917** | 0.894 | 0.841 | – | – |
| H3K4me1 | 0.606 | **0.712** | 0.690 | 0.594 | – | – |
| *Axis score* | *0.24* | ***1.00*** | *0.69* | *0.00* | *–* | *–* |
| **Single-base sensitivity** (trimmed-mean relative change, top-IC position) | | | | | | |
| CTCF | 0.653 | 0.548 | 0.685 | **0.807** | 0.654 | 0.677 |
| NRF1 | 0.144 | 0.096 | 0.302 | **0.507** | 0.323 | 0.384 |
| ELK1 | 0.111 | 0.085 | 0.159 | 0.238 | 0.170 | **0.243** |
| SP1 | 0.096 | 0.071 | 0.173 | **0.395** | 0.223 | 0.271 |
| NFYB | 0.194 | 0.175 | 0.245 | 0.400 | 0.291 | **0.502** |
| STAT5A | 0.249 | 0.206 | 0.257 | 0.147 | 0.201 | **0.369** |
| *Axis score* | *0.21* | *0.04* | *0.42* | *0.78* | *0.43* | ***0.80*** |
| **Motif discovery** (log2 enrichment fold) | | | | | | |
| CTCF | 1.067 | 1.040 | – | 1.056 | **1.192** | 1.029 |
| GATA1 | – | – | – | 0.801 | – | **0.812** |
| GATA2 | – | – | – | 0.807 | **0.882** | 0.807 |
| NFE2 | 0.734 | – | – | – | **0.934** | – |
| NFYB | 0.610 | – | – | 0.625 | **0.772** | 0.670 |
| NRF1 | 0.089 | 0.084 | – | 0.070 | **0.095** | 0.061 |
| RUNX1 | 0.677 | 0.632 | – | **0.825** | – | – |
| SP1 | – | – | – | **0.141** | – | 0.055 |
| STAT5A | 0.590 | 0.657 | – | – | **0.748** | 0.579 |
| TAL1 | – | – | – | 0.438 | – | **0.451** |
| *Axis score* | *0.23* | *0.30* | *–* | *0.32* | ***1.00*** | *0.30* |
| **Motif spacing** (rank-biserial r, 8 bp vs most distal spacing) | | | | | | |
| GATA1–TAL1, 8 bp | 0.339 | 0.368 | 0.301 | 0.153 | 0.574 | **0.628** |
| *Axis score* | *0.39* | *0.45* | *0.31* | *0.00* | *0.89* | ***1.00*** |
| **Variant effect (K562)** | | | | | | |
| Detection, auPRC | 0.533 | 0.547 | **0.557** | 0.521 | 0.489 | 0.494 |
| Direction, auROC | **0.871** | 0.867 | 0.867 | 0.867 | 0.805 | 0.847 |
| Effect size, ρ (signed) | 0.626 | 0.626 | **0.627** | 0.621 | 0.529 | 0.590 |
| *Axis score* | *0.88* | *0.93* | ***0.98*** | *0.78* | *0.00* | *0.44* |
| **Variant effect (patients)** | | | | | | |
| Detection, auPRC | 0.527 | 0.506 | **0.550** | 0.512 | 0.482 | 0.498 |
| Direction, auROC | 0.730 | 0.710 | 0.716 | **0.758** | 0.650 | 0.699 |
| Effect size, ρ (signed) | 0.294 | 0.271 | 0.279 | **0.336** | 0.194 | 0.258 |
| *Axis score* | *0.70* | *0.48* | *0.74* | ***0.82*** | *0.00* | *0.38* |

**b.** Tests behind the recommendations

| **Best model vs other model** | **Δ** | ***P*(A > B)** |
| --- | --- | --- |
| **Chromatin accessibility: Peak calling** (auPRC) | | |
| AlphaGenome vs Enigma | **0.051** | **1.000** |
| AlphaGenome vs ChromBPNet | **0.114** | **1.000** |
| AlphaGenome vs ASAP | **0.033** | **1.000** |
| **Chromatin accessibility: Peak strength** (Spearman ρ) | | |
| AlphaGenome vs Borzoi | **0.012** | **1.000** |
| AlphaGenome vs Enformer | **0.007** | **0.994** |
| AlphaGenome vs Enigma | **0.072** | **1.000** |
| AlphaGenome vs ChromBPNet | **0.079** | **1.000** |
| AlphaGenome vs ASAP | **0.102** | **1.000** |
| **Histone marks: Histone signal** (mean auPRC of the three marks) | | |
| Enformer vs Borzoi | **0.080** | **1.000** |
| Enformer vs AlphaGenome | **0.031** | **1.000** |
| Enformer vs Enigma | **0.101** | **1.000** |
| **Motif & grammar: Single-nt sensitivity** (axis score) | | |
| ASAP vs Borzoi | **0.589** | **1.000** |
| ASAP vs Enformer | **0.758** | **1.000** |
| ASAP vs AlphaGenome | **0.383** | **1.000** |
| ASAP vs Enigma | 0.027 | 0.945 |
| ASAP vs ChromBPNet | **0.375** | **1.000** |
| **Motif & grammar: Motif discovery** (axis score) | | |
| ChromBPNet vs Borzoi | **0.772** | **1.000** |
| ChromBPNet vs Enformer | **0.698** | **1.000** |
| ChromBPNet vs Enigma | **0.683** | **1.000** |
| ChromBPNet vs ASAP | **0.702** | **1.000** |
| **Motif & grammar: Composite spacing** (rank-biserial r) | | |
| ASAP vs Borzoi | **0.289** | **1.000** |
| ASAP vs Enformer | **0.260** | **1.000** |
| ASAP vs AlphaGenome | **0.327** | **1.000** |
| ASAP vs Enigma | **0.475** | **1.000** |
| ASAP vs ChromBPNet | 0.054 | 0.900 |
| **Variant effect (K562): Effect detection** (auROC) | | |
| Enformer vs Borzoi | **0.012** | **0.982** |
| Enformer vs AlphaGenome | 0.003 | 0.679 |
| Enformer vs Enigma | **0.017** | **0.994** |
| Enformer vs ChromBPNet | **0.041** | **1.000** |
| Enformer vs ASAP | **0.044** | **1.000** |
| **Variant effect (K562): Effect direction** (auROC) | | |
| Borzoi vs Enformer | 0.003 | 0.696 |
| Borzoi vs AlphaGenome | 0.004 | 0.742 |
| Borzoi vs Enigma | 0.004 | 0.731 |
| Borzoi vs ChromBPNet | **0.066** | **1.000** |
| Borzoi vs ASAP | **0.024** | **1.000** |
| **Variant effect (K562): Effect size** (ρ (signed)) | | |
| AlphaGenome vs Borzoi | 0.001 | 0.524 |
| AlphaGenome vs Enformer | 0.002 | 0.529 |
| AlphaGenome vs Enigma | 0.006 | 0.691 |
| AlphaGenome vs ChromBPNet | **0.098** | **1.000** |
| AlphaGenome vs ASAP | **0.037** | **0.999** |
| **Variant effect (AML): Effect detection** (auROC) | | |
| AlphaGenome vs Borzoi | **0.036** | **1.000** |
| AlphaGenome vs Enformer | **0.060** | **1.000** |
| AlphaGenome vs Enigma | **0.041** | **1.000** |
| AlphaGenome vs ChromBPNet | **0.069** | **1.000** |
| AlphaGenome vs ASAP | **0.056** | **1.000** |
| **Variant effect (AML): Effect direction** (auROC) | | |
| Enigma vs Borzoi | **0.028** | **1.000** |
| Enigma vs Enformer | **0.048** | **1.000** |
| Enigma vs AlphaGenome | **0.041** | **1.000** |
| Enigma vs ChromBPNet | **0.108** | **1.000** |
| Enigma vs ASAP | **0.058** | **1.000** |
| **Variant effect (AML): Effect size** (ρ (signed)) | | |
| Enigma vs Borzoi | **0.042** | **1.000** |
| Enigma vs Enformer | **0.065** | **1.000** |
| Enigma vs AlphaGenome | **0.057** | **1.000** |
| Enigma vs ChromBPNet | **0.141** | **1.000** |
| Enigma vs ASAP | **0.078** | **1.000** |

a, Peak strength, Spearman ρ between predicted and observed total peak signal across the 97,823 peaks predicted by all models. Histone signal, auPRC of each mark in GM12878. Single-base sensitivity, 10% trimmed mean of the relative change in predicted signal after mutating the highest-information position, on motif instances common to all models. Motif discovery, log2 fold enrichment of TF-MoDISco seqlets at the TF's genomic sites over shuffled expectation, for TFs a model recovered (TOMTOM q < 0.5) and located (empirical P < 0.05, fold > 1). Motif spacing, rank-biserial r between the 8-bp and the most distal spacing (GATA1–TAL1, ATAC_valley background); Enigma's responses were negative at all spacings. Variant effect, as in Supplementary Table 7. Axis score, values min-max scaled across the evaluated models within each sub-task and averaged over the sub-tasks of the axis. –, not evaluated. Bold, highest value in each row.

b, for each Table 3 task with a pairwise test, the best model by point estimate versus each other model; Δ, difference (best − other) in the quantity in parentheses. Paired bootstrap, B = 2,000; resampling units as in the Table 3 legend. Bold, P(A > B) < 0.05 or > 0.95; models not significantly different from the best are recommended in Table 3. Motif shuffle and TF footprint were ranked by the mean over six TFs without a pairwise test.
