## Supplementary Table S11 for "Benchmarking sequence-to-function models across regulatory genomics tasks and biological contexts"

**Supplementary Table S11.** Histone prediction set-up.

| **Model** | **Input** | **H3K27ac** | **H3K4me3** | **H3K4me1** | **Notes** |
| --- | --- | --- | --- | --- | --- |
| Enformer | Sequence | track 688 | track 1143 | track 690 | — |
| Borzoi | Sequence | track 2186 | track 2641 | track 2188 | — |
| AlphaGenome | Sequence | EFO:0002784, H3K27ac | EFO:0002784, H3K4me3 | EFO:0002784, H3K4me1 | Metadata gives biosample only, no ENCODE accession |
| Enigma | Sequence | fine-tuned head | fine-tuned head | fine-tuned head | Head-only fine-tuning |
| EPCOT | Sequence + ATAC-seq | index 239 | index 242^a^ | index 238 | — |
| SUCCEED | Sequence + ATAC-seq | channel 10 | channel 15 | channel 13 | — |

Unless marked or stated in Notes, tracks correspond to the reference experiments.

^a^ Trained on a different H3K4me3 experiment from the reference.

Enigma fine-tuning: training chr1–22 excluding chr2, 10, 20 and 21; validation chr20; validation Pearson r = 0.688 (H3K27ac), 0.801 (H3K4me3) and 0.703 (H3K4me1).
