## Supplementary Table S12 for "Benchmarking sequence-to-function models across regulatory genomics tasks and biological contexts"

**Supplementary Table S12.** Data sources.

| **Task** | **Cell line / cohort** | **Data** | **Format** | **Source / accession** | **Use** |
| --- | --- | --- | --- | --- | --- |
| Chromatin accessibility | K562 | ATAC-seq signal p-value | bigWig | ENCFF600FDO (ENCSR483RKN) | Reference signal |
|  | K562 | ATAC-seq replicated peaks | BED | ENCFF091NSB (ENCSR483RKN) | Peak set |
|  | K562 | DNase-seq read-depth normalized signal | bigWig | ENCFF954AAV (ENCSR335RHJ) | Reference signal for Borzoi and Enformer |
|  | K562 | DNase-seq peaks | BED | ENCFF950NIB (ENCSR335RHJ) | Peak set for Borzoi and Enformer |
|  | K562 | CAGE TSS | BED | ENCFF292DAB (ENCSR000CIL) | Distance-to-TSS stratification |
|  | K562 | H3K4me3, H3K27ac fold change | bigWig | ENCFF525ZRM (ENCSR668LDD), ENCFF779QTH (ENCSR000AKP) | Example locus selection |
|  | GM12878 | ATAC-seq signal p-value | bigWig | ENCFF667MDI (ENCSR637XSC) | Reference signal |
|  | GM12878 | ATAC-seq peaks | BED | ENCFF687HBT, ENCFF061QPG, ENCFF972TMS (ENCSR637XSC) | Peak set (≥ 2 of 3 replicates) |
|  | GM12878 | CAGE TSS | BED | ENCFF853HOH (ENCSR000CKA) | Distance-to-TSS stratification |
| Histone modifications | GM12878 | H3K27ac, H3K4me3, H3K4me1 fold change | bigWig | ENCFF469WVA (ENCSR000AKC), ENCFF280PUF (ENCSR000DRY), ENCFF831ZHL (ENCSR000AKF) | Reference signal |
|  | GM12878 | H3K27ac, H3K4me3, H3K4me1 replicated peaks | BED | ENCFF361XMX, ENCFF788FHY, ENCFF767DMH | In-peak evaluation |
|  | GM12878 | cCREs | BED | ENCFF068GHQ (ENCSR398LKB) | Promoter and enhancer labels |
|  | GM12878 | ATAC-seq alignments | BAM | ENCFF981FXV, ENCFF962FMH, ENCFF440GRZ (ENCSR637XSC) | EPCOT input |
|  | GM12878 | ATAC-seq alignments | BAM | ENCFF415FEC, ENCFF646NWY (ENCSR095QNB) | SUCCEED input |
| TF motifs | K562 | ChIP-seq peaks: CTCF, NRF1, ELK1, SP1, NFYB, STAT5A | BED | ENCFF396BZQ, ENCFF762CYI, ENCFF586MZX, ENCFF858NWA, ENCFF718ZFY, ENCFF187BVL | Motif sites |
|  | K562 | CTCF ChIP-seq optimal IDR peaks | BED | ENCFF119XFJ, ENCFF396BZQ, ENCFF519CXF, ENCFF843VHC | High-confidence CTCF sites |
|  | K562 | ChIP-seq peaks: GATA1, GATA2, RUNX1, YY1, TAL1, KLF1, NFE2 | BED | ENCFF657CTC, ENCFF242YZU, ENCFF545WXN, ENCFF398UQZ, ENCFF101DBG, ENCFF674KVR, ENCFF474PRJ | Seqlet precision |
|  | GM12878 | ChIP-seq peaks: CTCF | BED | ENCFF797SDL, ENCFF356LIU (ENCSR000AKB) | Motif sites, footprint |
|  | GM12878 | ChIP-seq peaks: EGR1, SPI1, IRF4, PAX5, EBF1 | BED | ENCFF637UJN, ENCFF071ZMW, ENCFF720YMW, ENCFF196JGP, ENCFF864NSW | Motif sites, footprint |
| Regulatory grammar | K562 | ChIP-seq peaks: GATA1, TAL1 | BED | ENCFF657CTC, ENCFF101DBG | Empirical spacing (SpaMo) |
|  | GM12878 | ChIP-seq peaks: BATF, IRF4 | BED | ENCFF832YIE, ENCFF720YMW | Empirical spacing (SpaMo) |
| Variant effects | K562 | MPRA allelic effects | TSV | Siraj et al., 2026 | Ground truth |
|  | GM12878 | Phased genotypes | VCF | ENCFF143GVY (ENCSR392PEL) | Heterozygous SNVs |
|  | GM12878 | ATAC-seq alignments | BAM | ENCFF415FEC (ENCSR095QNB) | Allelic imbalance |
|  | GM12878 | Copy-number variation calls | BED | ENCFF095VVE (ENCSR000BBM) | CNV masking |
|  | AML (n = 22) | WGS and ATAC-seq | BAM | dbGaP phs000159.v15.p5 | Variant calls, allelic imbalance |
| Shared failure regions | K562 | cCREs | BED | ENCFF286VQG (ENCSR913HQX) | cCRE class |
|  | — | RepeatMasker; phyloP100way | BED; bigWig | UCSC | Repeat coverage; conservation |
| Reference and annotation | — | Genome assembly | FASTA | UCSC hg38 | All analyses |
|  | — | Blacklisted and low-mappability regions | BED | Kelley et al., 2018 | Region filtering |
|  | — | ENCODE blacklist v2 | BED | Amemiya et al., 2019 | AML variant filtering |
|  | — | Genome stratifications v3.0 | BED | GIAB | AML variant filtering |
|  | — | GENCODE v38 | GTF | GENCODE | Gene annotation |
|  | — | JASPAR 2026 | MEME | JASPAR | Motif scanning and matching |
|  | — | hg19ToHg38 chain | Chain | UCSC | Coordinate liftover |
